# Why small gene screens hide the high-dimensional structure of cellular gene interactions

**DOI:** 10.64898/2026.12.16.774718

**Authors:** Gábor Galgóczi, István Vona

## Abstract

In small pairwise assays of mutations or genes, a compact folded domain and a yeast cell both yield pooled effective dimensions below three. At a sample size of 1,045, however, the protein stays near three while the cell reaches 30. Here we derive an exact finite-sample formula showing that the dimension observed in a small sample depends on how strongly interactions concentrate onto specific sites and pairs. Couplings spread throughout a protein fold appear immediately in small samples, whereas cellular modes concentrated on protein complexes stay hidden until those complexes are sampled. Spreading the same number of genes over separate complexes more than doubles the pooled dimension in yeast (2.78 to 5.88) and improves prediction of unmeasured gene pairs in human K562 cells, though prediction gains in Jurkat cells are small or absent.

---

Many systems with thousands of microscopic components respond along only two or three collective dimensions. In a compact folded domain, mutations throughout the fold add into shared thermodynamic variables such as folding free energy and binding affinity; nonlinear readout of those few variables couples pairs of mutations globally and collapses the interaction matrix onto two or three delocalised modes ^1,2^ (Fig. 1a; Supplementary Note 1). Similar low-dimensional behaviour reported in genetic, neural and ecological measurements has motivated theories in which biological responses are generically governed by a handful of soft modes. ^3,4^ That conclusion, however, assumes that the dimension observed in a small sample reflects the full system.

**Fig. 1.**
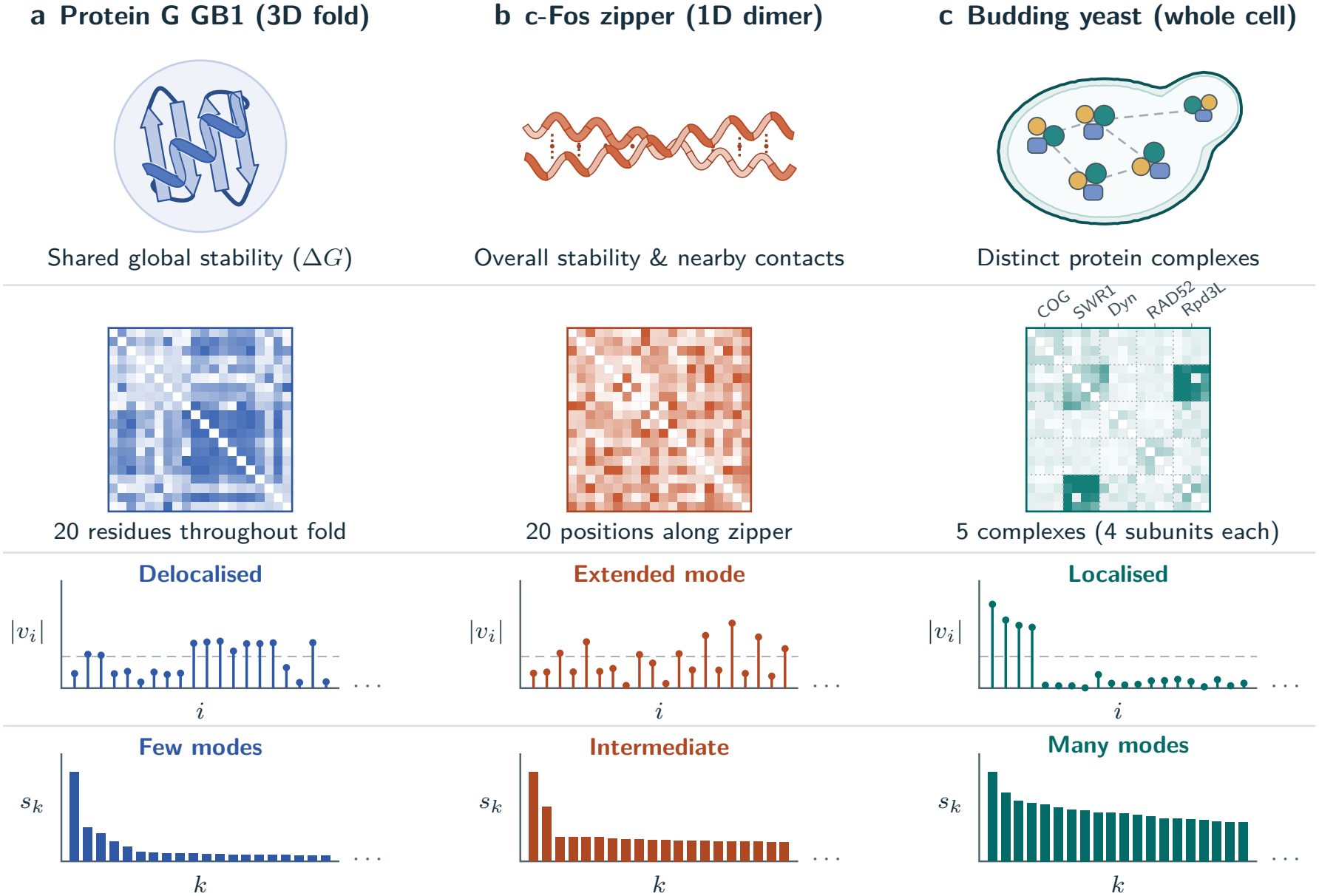
Leading interaction patterns span many sites in proteins, whereas yeast has many modes concentrated on complexes. The effective dimension *D*_*L*_ counts distinct interaction patterns (modes) in the full dataset, giving more weight to stronger modes (Table 1). Below the illustrative structures, matrices show pairwise interaction strengths |*H*_*ij*_| after subtracting individual effects as in equation (1); darker colours indicate stronger interactions up to each window’s 95th percentile, grey marks unmeasured pairs and the white diagonal marks zero (Methods). The third row shows the strongest mode from each full dataset, rescaled over the 20 sites or genes shown (dashed line, equal contributions). The bottom row compares the 20 strongest modes, with each bar showing a singular value relative to the largest (*s*_*k*_*/s*_1_). **a**, Mutations throughout the GB1 domain of protein G affect its stability, and a few modes dominate (*D*_*L*_ = 2.67 for 1,045 substitutions). **b**, In the c-Fos leucine zipper, Fos–Jun dimer stability links distant sites while contacts between nearby sites add more modes (*D*_*L*_ = 10.28 for 190 substitutions). **c**, Yeast has many more modes (*D*_*L*_ = 34.87 for 2,000 genes); among the 20 genes shown, the four encoding COG subunits dominate the strongest mode.

In a living cell, work is divided among dozens of distinct protein complexes and pathways. ^5,6^ Couplings within and between separate complexes generate many independent modes, each localised on a small group of genes. A small assay that touches only a few complexes, or samples several subunits of the same complex, therefore sees a low-dimensional projection even when the full cellular matrix is high-dimensional (Fig. 1c).

**Table 1.** Empirical pairwise interaction datasets from single protein domains to whole cells. Pool size *L* counts assayed amino-acid substitutions (GB1, c-Fos), residue positions (GRB2 SH3, PSD95 PDZ3) or genes (human K562, human Jurkat, budding yeast). Measured pairs report unordered off-diagonal pairs and percentage Of 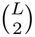. Small-sample *D*(24) and full-pool *D*_*L*_ report corrected effective dimensions (Methods and Supplementary Note 3; for GB1, values include yeast-matched noise; unperturbed *D*_*L*_ = 2.67; *D*(24) uses 2,048 draws, or 1,024 draws for 448-gene K562 from Supplementary Note 4). Leading-mode IPR reports mean normalised inverse participation ratio 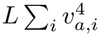 over the first three modes, with the first ten modes in parentheses. Dashes mark position-averaged or single-size datasets not subsampled at *n* = 24.

| System | Geometry | Assay | Size *L* | Pairs (%) | *D*(24) | Full *D<sub>L</sub>* | IPR (3; 10) |
|---|---|---|---|---|---|---|---|
| Protein G GB1<sup>9</sup> | 3D protein fold | Fc binding | 1,045 | 535,917 (98.2%) | 2.47 | 2.67 | 3.14 (6.17) |
| GRB2 SH3<sup>17</sup> | 3D protein fold | Abundance (folding) | 56 | 1,282 (83.2%) | — | 2.39 | — |
| GRB2 SH3<sup>17</sup> | 3D protein fold | GAB2 binding | 56 | 1,540 (100.0%) | — | 1.61 | — |
| PSD95 PDZ3<sup>17</sup> | 3D protein fold | Abundance (folding) | 84 | 569 (16.3%) | — | 1.62 | — |
| PSD95 PDZ3<sup>17</sup> | 3D protein fold | CRIPT binding | 84 | 575 (16.5%) | — | 1.12 | — |
| c-Fos zipper<sup>15</sup> | 1D protein dimer | Fos–Jun binding | 190 | 17,290 (96.3%) | — | 10.28 | 2.74 (3.79) |
| Human K562<sup>10</sup> | Modular cell | CRISPRi (shared) | 378 | 71,253 (100.0%) | 4.52 | 9.10 | 5.24 (6.11) |
| Human K562<sup>10</sup> | Modular cell | CRISPRi (complete) | 448 | 100,128 (100.0%) | 4.92 | 11.84 | 4.33 (6.36) |
| Human Jurkat<sup>10</sup> | Modular cell | CRISPRi growth | 378 | 71,253 (100.0%) | 4.89 | 20.08 | 5.37 (6.81) |
| Budding yeast<sup>6</sup> | Modular cell | Double-mutant growth | 2,000 | 1,786,696 (89.4%) | 2.34 | 34.87 | 33.51 (26.55) |

Because the number of pairs grows quadratically with the number of mutations or genes, most experiments assay only a few dozen of them, leaving a modular cell and a low-dimensional protein looking alike. ^7,8^ Here we derive how the observed dimension scales with sample size, using this law to separate collective protein folds from modular yeast and human cells and to design small gene panels that resolve more cellular interactions at fixed experimental cost.

## Pairwise couplings and effective dimension

Before counting interaction modes, we must remove the individual effect of each mutation or gene knockdown, such as a destabilising mutation or slow-growing gene deletion that shifts binding or growth with all of its partners. For a pair of mutations or genes *i* and *j*, we write the measured phenotype as

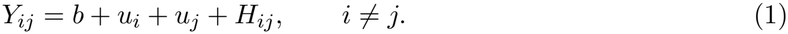

We fit a common baseline *b* and an individual offset *u*_*i*_ for each site from pair measurements, leaving the residual *H*_*ij*_ as the pairwise coupling on this scale. Comparing *i* and *k* over partners *j* and *l* gives the four-pair contrast (*Y*_*ij*_ − *Y*_*kj*_) − (*Y*_*il*_ − *Y*_*kl*_), which cancels *b* and all four offsets whatever their fitted values. Like four-antenna log-closure ratios in radio interferometry, ^21^ this contrast removes individual baselines from pairwise measurements alone, without single-mutant or wild-type controls.

Each row of the symmetric matrix *H* describes one interaction profile. We set *H*_*ii*_ = 0 and decompose *H* into orthogonal modes. For singular values *s*_*a*_ the participation ratio is

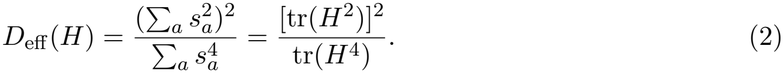

If *m* modes share the squared interaction strength equally and the others vanish, *D*_eff_ = *m*. A weak additional mode increases the rank by one but barely changes *D*_eff_.

### Divergence of proteins and cells

Figure 1 demonstrates three ways couplings can be distributed over mutations or genes. Within a compact folded domain, mutations throughout the fold couple through shared stability and binding, so even a small sample detects the delocalised modes (Fig. 1a). In an extended helical dimer, overall binding stability still couples distant sites, so *H* is not purely diagonal; nearby contacts along the helix add further extended modes (Fig. 1b). In a whole cell, by contrast, modes localise on discrete protein complexes, so a small sample misses most complexes unless genes are dispersed among them (Fig. 1c).

We drew random subsets of *n* mutations from the GB1 domain of protein G ^9^ and *n* genes from budding yeast ^6^ and human Jurkat cells,^10^ retaining all measured pairs within each *n* × *n* subset and refitting the individual offsets. Because noisy denominators can fluctuate near zero in small draws, we averaged the numerator and denominator of equation (2) over draws before dividing. This pooled dimension weights draws by tr(*H*^4^) and can therefore differ from the mean of single-draw dimensions.

Because tr(*H*^2^) and tr(*H*^4^) sum closed two- and four-step walks over mutations or genes (*H*_*ij*_*H*_*jk*_*H*_*kl*_*H*_*li*_), we avoided filling missing pairs with zeros by summing only walks whose pairs were all measured and dividing each walk type by the fraction observed (Methods). To cancel measurement noise on multi-pair walks, we multiplied two replicate matrices: the two opposite mating directions (*i* × *j* and *j* × *i*) in yeast, two biological replicates in Jurkat, and two copies of GB1 with independent added noise matched to the yeast replicate correlation.

At a sample size of 24, the pooled dimension was 2.47 for GB1 and 2.34 for yeast (Fig. 2a and Table 1). By *n* = 120 the yeast value had risen to 8.21, and at 1,045, the largest common sample size, the two values were 2.67 and 29.98, respectively (the GB1 curve was also nearly flat without added noise). Two other compact folded domains, GRB2 SH3 and PSD95 PDZ3, ^17^ were similarly low-dimensional in abundance and binding assays (1.12–2.39), whereas 190 mutations along the rod-like c-Fos leucine zipper assayed for Fos–Jun binding^15^ gave an intermediate dimension of 10.28 (Fig. 1b and Table 1; Methods). Dimension thus follows coupling geometry even within single molecules: cooperative 3D folds collapse couplings onto two or three global modes, whereas adding nearby contacts along a 1D rod supports ten extended modes even at a smaller sample size.

**Fig. 2.**
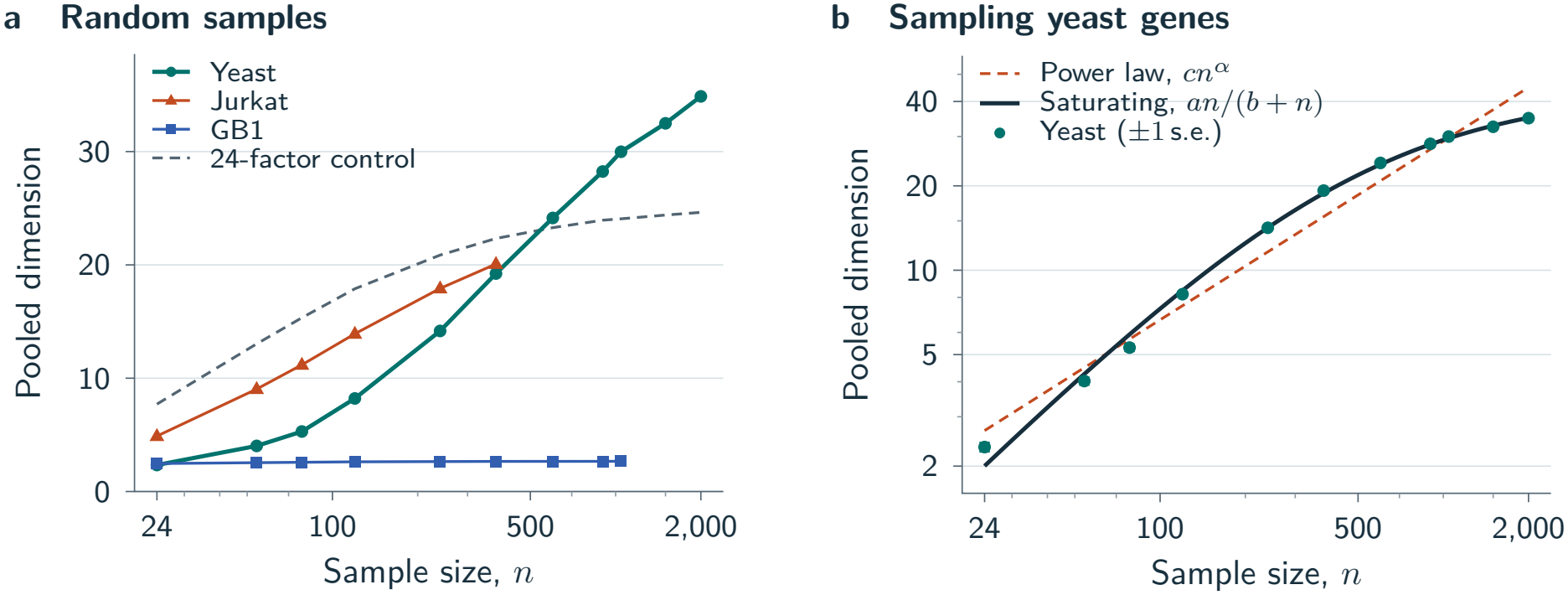
Effective dimension rises with sample size in cells but stays near three in GB1. **a**, We sampled substitutions in GB1 and genes in yeast and human Jurkat cells at random. From 24 to 1,045 genes, the pooled dimension in yeast rose from 2.34 to 29.98, whereas in GB1 it stayed near 2.5–2.7. We added noise to GB1 and the simulated 24-factor control (dashed) to match the yeast assay. **b**, A curve that levels off (*an/*(*b* + *n*), solid) fits the 11 yeast estimates better than a power law (*cn*^*α*^, dashed) on logarithmic axes. Shading in **a** and error bars in **b** show ±1 standard error from repeated sampling of yeast genes.

Multiplying two noisy replicates removes expected measurement error on multi-pair loops when errors are independent, whereas single-pair retraces in tr(*H*^4^) still square error on the same pair and require subtracting a fourth-moment noise term that can fluctuate below zero in small samples. Truncating negative estimates of this fourth-power sum at zero pulls pure Gaussian noise to a pooled ratio near two (1.92 ± 0.15 on 24-gene yeast masks), so an estimate near two at *n* = 24 does not by itself count active modes. Omitting truncation gave 2.86 versus 2.34 at 24 genes and 8.09 versus 5.30 at 78 genes (2,048 draws), compared with 30.21 and 29.98 at 1,045 genes (256 draws), so the tenfold rise in yeast relative to GB1 holds either way (Supplementary Note 4 and Supplementary Table S1).

The rise in yeast dimension slowed as sample size grew (Fig. 2b): refitting both curves to sizes up to 1,045 genes predicted 35.2 at 2,000 genes for the saturating curve *an/*(*b* + *n*) and 54.0 for the power law, compared with 34.9 observed in the full 2,000-gene matrix. Within this 2,000-gene pool, the saturating curve *an/*(*b* + *n*) fitted these estimates much more closely than the power law.

In a simulated matrix with 24 delocalised modes, the sampled dimension also rose from 7.71 at *n* = 24 to 24.63 at *n* = 2,000 (Fig. 2a), because a small submatrix cannot display more modes than its size. Yet yeast started threefold lower at *n* = 24 (2.34 versus 7.71) despite having more modes overall, overtaking the delocalised control only near 600 genes; total mode count alone therefore cannot explain the small-sample suppression.

### Finite-sample scaling and localisation

Two interaction matrices with the exact same eigenvalue spectrum can produce markedly different small-sample curves when their modes differ in localisation. Consider two matrices of size 2,000 with identical spectra, each composed of 20 disconnected blocks of 100 indices carrying two unit modes per block: in one matrix the squared weight is shared evenly over each block, whereas in the other six indices per half-block carry 90% of it. Both matrices have full dimension 40, yet random samples of 120 rows yield pooled dimensions of 23.8 and 5.8, respectively (Fig. 3a).

**Fig. 3.**
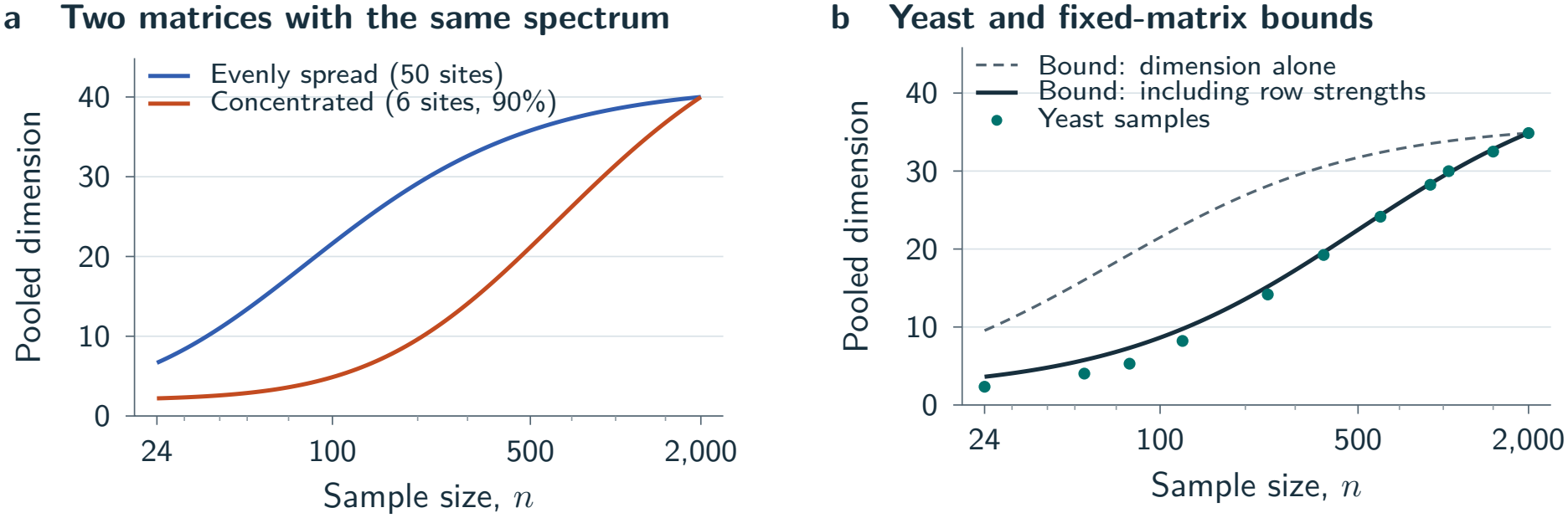
Interactions concentrated on a few sites are harder to detect in small samples. **a**, Both model matrices have 2,000 sites in 20 blocks and 40 equally strong modes. In each half of a block, all 50 sites contribute equally (blue) or six account for 90% of the squared interaction strength (orange). Equation (3) gives the two curves: the pooled dimension first reaches 21, halfway between 2 and 40, at 95 sites (blue) and 495 sites (orange). **b**, Upper bounds on the pooled dimension for a fixed yeast interaction matrix. At 378 genes, the bound is 30.6 using the full dimension alone (dashed); including each gene’s interaction strength lowers it to 19.6 (solid), close to the observed 19.24. Estimates (points, ±1 standard error) can cross the curves because we refit gene effects and correct for noise.

To understand the difference, fix a non-zero symmetric matrix *H* of size *L* with zero diagonal. Choose *n* indices uniformly without replacement and retain those rows and columns without refitting. Let 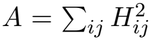 and *T* = tr(*H*^4^), so *D*_*L*_ ≡ *D*_eff_(*H*) = *A*^2^*/T*. Use subscripts *n* for the corresponding quantities in the sample.

Each term *H*_*ij*_*H*_*jk*_*H*_*kl*_*H*_*li*_ in *T* traces a closed path of four steps. A path that retraces one pair survives whenever its two endpoints are sampled. A path through four different indices needs all four. The weight of paths with repeated indices depends on two sums. The first, 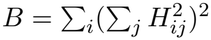, is large when a few rows dominate. The second, 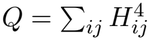, is large when a few pairs dominate. The contributions from two and three indices in 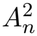 are exactly twice those in *T*_*n*_. They cancel in 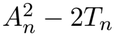. Every non-zero matrix of this kind on two or three indices therefore has dimension two. Each remaining term survives with the probability of sampling four specified indices. Counting these terms gives the exact pooled dimension for 4 ≤ *n* ≤ *L* (Supplementary Note 2),

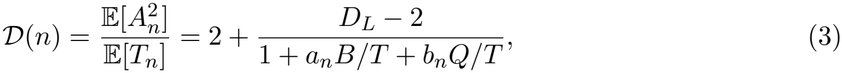

where *a*_*n*_ = 2(*L* − *n*)/(*n* − 3) and *b*_*n*_ = (*L* − *n*)(*L* − *n* − 1)/[(*n* − 2)(*n* − 3)]. When 1 ≪ *n≪ L*, the two coefficients scale as 2*L/n* and (*L*/*n*)^2^. The contribution of repeated pairs thus falls faster than that of repeated rows.

For *D*_*L*_ > 2, the pooled dimension rises with *n*. It reaches at least halfway from two to *D*_*L*_ when

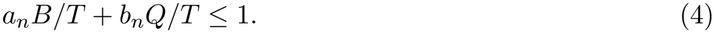

The first sample sizes to meet this condition are 95 and 495 in the two matrices. Concentrating the weight within each block thus increases the required sample size by a factor of 5.2 without changing any eigenvalue.

In yeast, interaction strength concentrates on a fraction of the genes: the ratio *A*^2^*/B*, which counts the effective number of rows carrying that strength just as equation (2) counts modes, is about 347 rather than 2,000. Knowing only the full dimension gives an upper bound of about 30.6 at 378 genes for a fixed matrix, whereas including the row strengths lowers the bound to 19.59, close to the observed 19.24 (Fig. 3b). Although equation (3) holds the matrix fixed whereas empirical subsets refit the offsets *u*_*i*_, complete human CRISPR interference screens in K562 and Jurkat cells^10^ show that cross-replicate products cut noise-inflated full-dataset dimensions from 34.31 to 11.84 and from 78.23 to 20.08, while refitting *u*_*i*_ within each subset accounts for only 2.4% and 1.1% of the rise with sample size (Supplementary Note 4, Supplementary Fig. S2 and Supplementary Table S3).

### Mode localisation on protein complexes

A gene can have a large row strength because it dominates one mode or because it contributes to many. For eigenvalues *λ*_*a*_ and normalised eigenvectors *v*_*a*_ of a symmetric interaction matrix, the row strength is

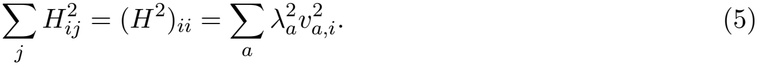

To distinguish these possibilities, we measured the localisation of each mode using its normalized inverse participation ratio, ^11^ 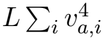. A mode spread equally over all *L* sites has IPR = 1, a mode confined equally to one-tenth of them has IPR = 10, and an isotropic random unit vector has mean IPR = 3*L*/(*L* + 2) ≈ 3.

For the three leading modes the average was 3.14 in GB1, 2.74 in the c-Fos leucine zipper and 33.51 in yeast (Fig. 4a and Table 1). K562 and Jurkat gave 5.24 and 5.37 for the same 378 genes. Including the first ten modes gave 3.79 in c-Fos and brought the GB1 and human averages close together, between 6.11 and 6.81. The yeast average remained high at 26.55. These estimates use the GB1 residual matrix and the symmetrised product of replicate residual matrices for the cellular assays (Methods).

**Fig. 4.**
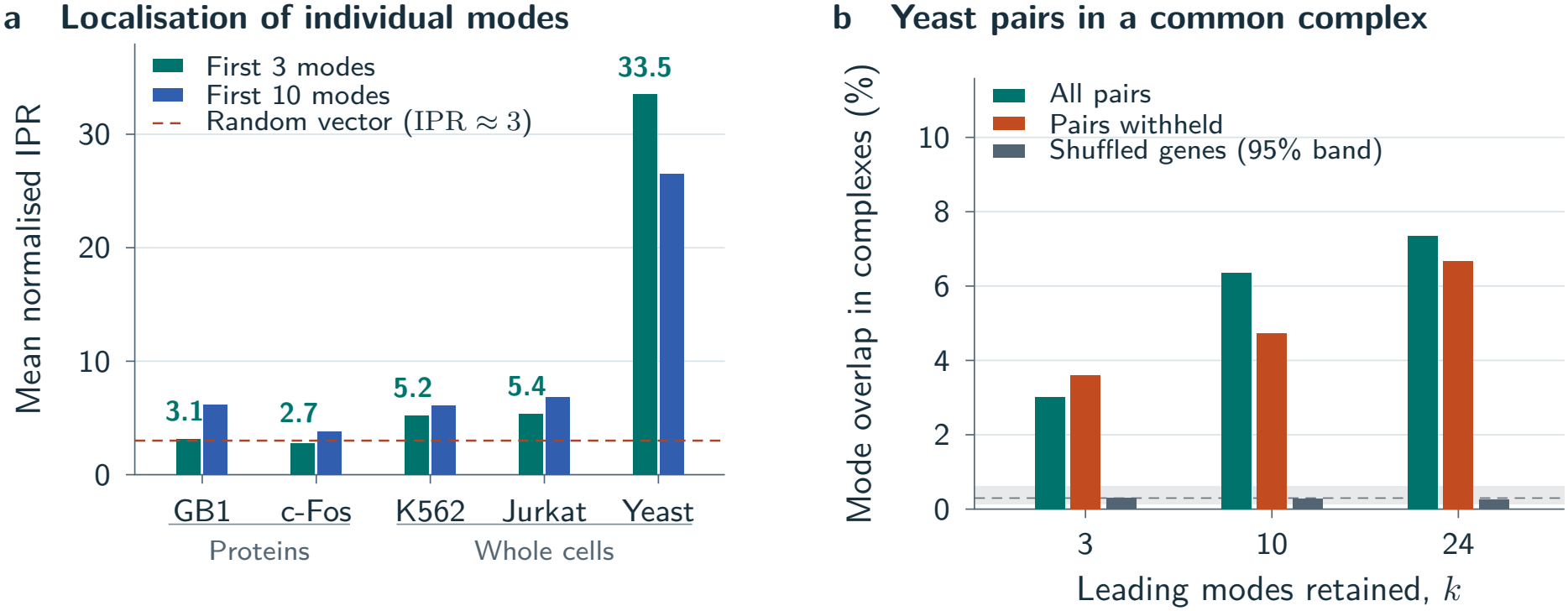
Cellular modes concentrate on fewer sites than protein modes and link subunits of the same yeast complex. **a**, A higher normalised inverse participation ratio (IPR) means that fewer sites or genes dominate a mode. The mean IPR for the three strongest modes (teal; numbers above bars) was 33.51 in yeast, 3.14 in GB1 and 2.74 in c-Fos; blue bars show the mean for the ten strongest modes, and the dashed line marks the expected IPR for a random vector (about 3). We used the same 378 genes for K562 and Jurkat cells. **b**, Overlap measures how strongly two genes contribute to the same combination of modes. For the three strongest modes, 1,587 pairs within yeast protein complexes accounted for 3.02% of total overlap (teal), and excluding their 1,399 measured interactions before fitting raised this share to 3.59% (orange). Grey bars show averages after shuffling labels among genes with similar coverage and interaction strength; for three modes, the mean was 0.30% and the shaded band spans the middle 95% of results (0.13–0.61%; 0.28% and 0.12–0.59% when withholding co-complex pairs).

To test whether these localised modes align with functionally related genes, we projected each gene onto the leading modes and squared the scalar product of these coordinate vectors for every pair. The resulting mode overlap (squared off-diagonal projector weight) is large whenever two genes contribute strongly to the same combination of modes, irrespective of their relative sign, and is invariant under orthogonal rotations within the chosen subspace.

In yeast, pairs annotated to the same physical protein complex in an independent curated catalogue^6^ carried 3.02% of this weight for the first three modes, compared with 0.30% on average after permuting labels among genes with similar coverage and row strength (Fig. 4b).

One explanation is that pairs of subunits in a complex have strong direct genetic interactions.^12^ We therefore withheld every measured pair listed in that complex catalogue before fitting the profiles. The annotated pairs still carried 3.59% of the weight, compared with 0.28% after matched permutations. Interactions with other genes thus carry information about complex membership. This suggests a way to choose genes for a screen without first measuring their interactions.

### Grouped versus dispersed gene panels

Localisation on protein complexes implies that assaying several subunits of one complex repeats nearly the same interaction profile. As a toy model, suppose each complex has three subunits that share identical interactions with other complexes and none with one another. Assaying all three subunits repeats every row and column of the complex interaction matrix three times: every non-zero singular value triples, leaving the effective dimension unchanged (Supplementary Note 5). To test how much of this redundancy survives in yeast, we linked genes whose products share a protein complex. We defined each connected component of the resulting network as a group. A group can span several overlapping complexes. We chose 48 groups and drew three mutually linked genes from each.

We then divided these 144 genes among three panels in two ways (Fig. 5a). Keeping each triple together gave 16 groups per panel. Sending one member of each triple to each panel gave 48. Both designs used every gene once and offered 1,128 possible pairs per panel. The measured fractions were almost identical, 89.3% and 89.2%.

**Fig. 5.**
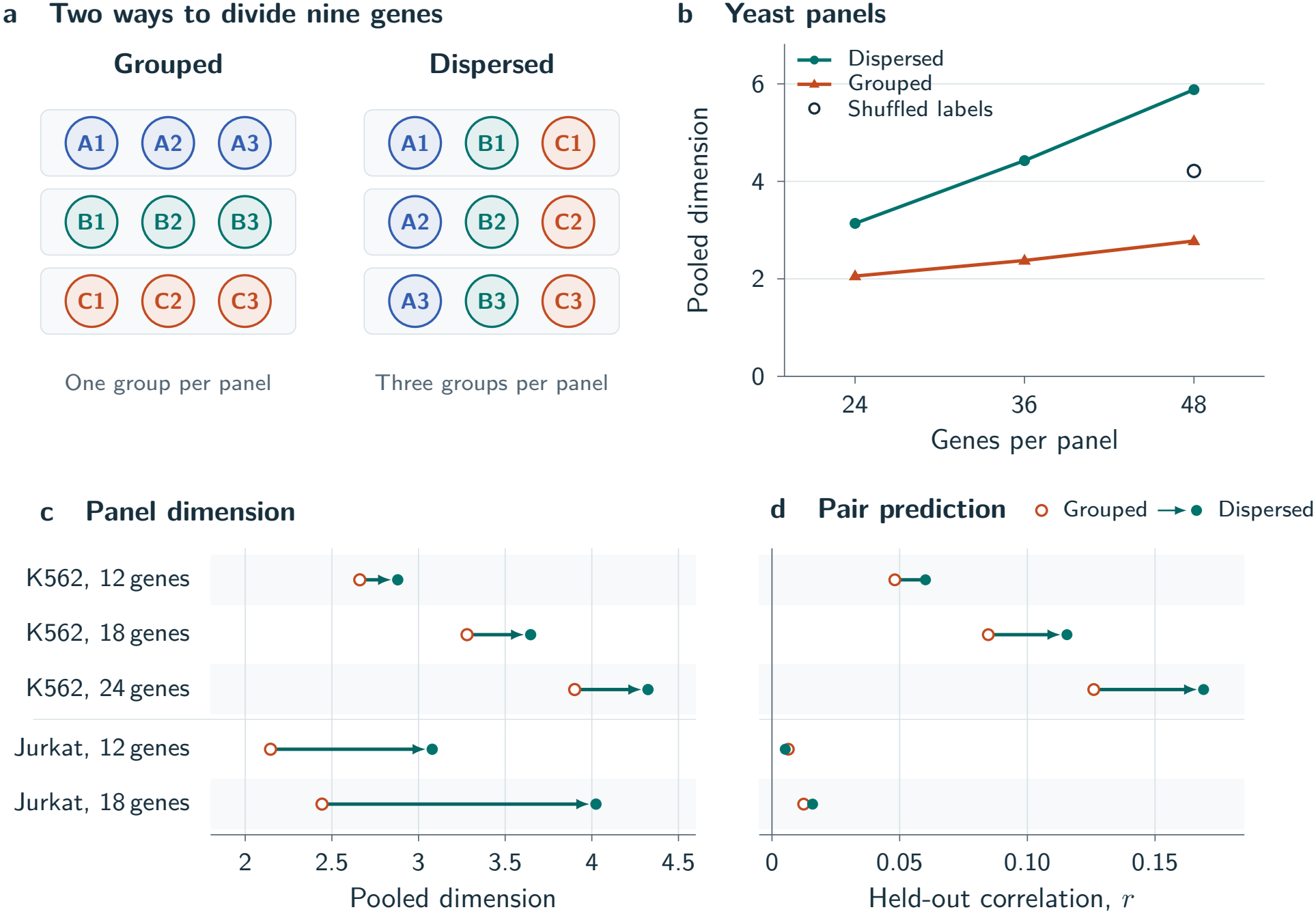
Sampling more protein complexes at fixed panel size reveals more modes and improves pair prediction. **a**, Both designs divide the same nine genes among three panels (rows). Letters mark groups linked by shared protein complexes and numbers identify genes within each group: grouped panels keep each triple together, whereas dispersed panels take one gene from each triple. **b**, With 48 yeast genes per panel, the pooled dimension more than doubled from 2.78 (grouped) to 5.88 (dispersed), while shuffling group labels gave 4.23 and 4.19 (mean 4.21, open circle). Standard errors of the paired differences at 24, 36 and 48 genes were 0.047, 0.046 and 0.041, respectively. **c**, Dispersed panels (filled teal circles) gave higher dimensions than grouped panels (open orange circles) at every size tested in human K562 and Jurkat cells; estimates in **b** and **c** pool 2,048 paired draws per size. **d**, From measurements involving panel genes in the first replicate, we predicted all 44,850 interactions among 300 other genes; points show the mean Pearson correlation (*r*) with the second replicate over 512 paired draws. Dispersed panels improved predictions at every size in K562, whereas in Jurkat the gain was small at 18 genes and absent at 12 (Supplementary Table S2).

The dimension rose from 2.78 in grouped panels to 5.88 in dispersed panels (Fig. 5b). Shuffling group labels before allocating the genes gave 4.23 and 4.19 in the two arrangements. Thus dispersion raised dimension by 40% relative to shuffled labels and more than doubled it relative to grouping. The effect persisted at 24 and 36 genes per panel.

Only the grouped panels contain pairs from the same triple. Omitting those entries from both panel matrices before fitting left an even larger separation, 2.07 versus 5.84. Using the deviation from multiplicative fitness in place of log fitness also preserved the ordering, with dimensions of 3.63 and 6.83. Omitting the fourth-power truncation gave 2.79 and 6.12 (Supplementary Note 5). We next used independent annotations of human protein complexes ^13^ to apply the same rule in K562 and Jurkat cells. We specified the grouping rule, candidate panel sizes and prediction method before accessing the annotations or extracting the 448-gene K562 dataset. Dispersing the genes raised the dimension at every eligible size in both cell lines (Fig. 5c).

Omitting the same entries in human panels left gains of 0.97 in K562 at 24 genes and 0.53 in Jurkat at 18 genes. Shuffling group labels reduced the corresponding gains to 0.027 and 0.005 (Supplementary Note 5). In both yeast and human cells, spreading a fixed number of genes over distinct protein complexes thus resolves substantially more independent interaction modes than sampling multiple subunits per complex.

### Predicting unmeasured gene pairs

If dispersing a gene panel resolves more independent complex modes, assaying external genes against that panel should better reconstruct unmeasured interactions among the external genes when signal exceeds replicate noise. To test this in K562 and Jurkat cells, in each draw we selected 300 remaining genes outside the 3*n* genes allocated to that draw’s panels: using interactions measured in the first replicate within an *n*-gene panel and between that panel and the 300 external genes, we predicted all 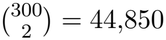 pairs among the external genes and evaluated them against the second replicate (Methods).

With 18-gene panels, dispersion increased dimension more in Jurkat than in K562 (1.58 versus 0.37). The prediction gains followed the opposite order (Fig. 5c,d). The correlation rose from 0.0124 to 0.0159 in Jurkat and from 0.0847 to 0.1155 in K562. With 12-gene panels in Jurkat there was no improvement.

In K562, each 24-gene panel used 276 pairs within the panel and 7,200 pairs linking the panel to the 300 external genes. Dispersion raised the correlation from 0.1260 to 0.1690 (Δ*r* = 0.0430 ± 0.0019). In K562, 24-gene panels lowered squared error on the second replicate by 2.27% for dispersed panels versus 1.64% for grouped panels compared with predicting zero, whereas in Jurkat and yeast squared-error reductions were near zero or negative (at most 0.13%; Supplementary Table S2). Replicates agree more closely in K562 than in Jurkat (*r* = 0.37 versus 0.24), and the full K562 dataset has a lower dimension. With two cell lines we cannot separate these effects.

### Collective coupling versus modular sampling

Low observed dimension in a small pairwise assay is therefore weak evidence that a system is governed by a few global variables. In a compact domain such as GB1, the nearly constant dimension near three is consistent with thermodynamic models based on shared folding and binding energies. ^2,4,14^ In yeast, by contrast, systematic trends of mutational effects with background fitness ^7,8^ describe variation along one coordinate that coexists with a high full-matrix dimension and leading modes enriched on protein complexes once individual gene offsets are removed. Equation (3) explains how concentration of interaction strength over rows and pairs keeps the dimension of a small random sample near two, motivating a direct test of gene selection at fixed panel size. In the yeast and human screens studied here, spreading panel genes over distinct protein complexes increased the pooled dimension, while gains in predicting unmeasured pairs depended on the cell line and panel size.

## Methods

### Datasets and subsampling

#### Experimental datasets

All analyses use published pairwise measurements (Table 1). We count an unordered pair once when reporting coverage. The spectral sums below include both orientations. The choice of response scale, which mutations or genes enter the matrix and how the offsets are fitted all affect the residuals.

##### GB1

We used log binding enrichment for 1,045 amino-acid substitutions at 55 sites.^9^ Two substitutions at one site cannot occur in the same molecule. Of the 536,085 pairs at distinct sites, 535,917 were measured. They account for 98.25% of all off-diagonal entries.

##### Yeast

We selected the 2,000 genes with the densest coverage in reciprocal crosses. ^6^ Both orientations were measured for 1,786,696 pairs. We used ln(*W*_*AB*_ + 0.02), where *W*_*AB*_ is double-mutant fitness. For selected comparisons we used the deviation *ε* = *W*_*AB*_ − *W*_*A*_*W*_*B*_ from the product of the single-mutant fitnesses. Reciprocal crosses can share systematic errors. The Yeast Gene Order Browser ^16^ identified 123 measured pairs of paralogues arising from whole-genome duplication in this pool.

##### Human cells

We used the gene-level interaction scores in Supplementary Table 5 of Horlbeck *et al*. ^10^ These scores already account for a fitted relationship between single- and double-knockdown phenotypes in the original screens. We excluded the non-targeting control and rows filtered to zero. The 378 genes common to K562 and Jurkat had complete coverage in both replicates (71,253 pairs per dataset). We used this intersection to compare sample sizes and mode localisation between cell lines. From 24 to 378 genes (2,048 draws at 24 genes), the estimates rose from 4.52 to 9.10 in K562 and from 4.89 to 20.08 in Jurkat. The larger complete K562 set contained 448 genes (100,128 pairs). Figure 5c,d uses the 448-gene K562 and 378-gene Jurkat sets (and Supplementary Note 4 tests offset refitting on all three sets).

##### Other proteins

For GRB2 SH3 (56 positions; 1,282 abundance and 1,540 GAB2-binding pairs) and PSD95 PDZ3 (84 positions; 569 abundance and 575 CRIPT-binding pairs), where abundance serves as a proxy for folding, we formed antithetic pseudo-replicates from the double-mutant fitness estimates and standard errors of Faure *et al*.^17^ over position pairs covered by at least three double mutants (Supplementary Note 4). Because every measured pair in PSD95 PDZ3 touches one of eight focal positions and antithetic pseudo-replicates bias the fourth-moment sum downward by 2*σ*^4^ per pair (Supplementary Note 4), we treat GRB2 SH3 and PSD95 PDZ3 as exploratory qualitative comparisons alongside GB1. For c-Fos we used biological replicates 1 and 2 for 17,290 pairs among 190 substitutions in Fos assayed in *cis* for binding to Jun.^15^ For the 20 × 20 windows in Fig. 1, we selected the substitution with largest row strength at 20 evenly spaced residue positions in GB1 (Q228 to E282) and high-coverage c-Fos variants (positions 1 to 32), and four subunits from each of five curated yeast complexes (COG, SWR1, dynein/dynactin, RAD52 and Rpd3L), plotting replicate-averaged residuals for |*H*_*ij*_| and cross-replicate square-root eigenvalues for *s*_*k*_*/s*_1_ in c-Fos and yeast.

### Subsampling and curve fitting

We sampled *n* indices uniformly without replacement. For Fig. 2a,b we used 2,048 draws at 24, 54, 78, 120 and 240, 1,024 at 378 (and the exact full 378-gene matrix for human cells), 512 at 600,

256 at 900 and 1,045, 128 at 1,500, and the full 2,000-gene yeast matrix (32 noise draws for the 24-factor control at 2,000). Each series stops at the size of the dataset. We redrew simulated noise in each draw.

We fitted *cn*^*α*^ and *an/*(*b* + *n*) by unweighted least squares in log dimension to the 11 rounded yeast estimates. The root-mean-square log errors were 0.147 and 0.061, respectively, or 0.183 and 0.081 when leaving out one size at a time. The power-law exponent was 0.637 in yeast and 0.019 in GB1. For the extrapolation to 2,000 genes we omitted both 1,500 and 2,000 from the yeast fit. All sizes draw from the same 2,000-gene dataset, so this comparison tests the shape of the curve within the selected pool.

### Estimating effective dimension

#### Fitting offsets and correcting for missing pairs

We fitted the offsets in equation (1) separately for each measurement and sample.^18,19^ For the symmetric binary observation mask *M*, with *M*_*ii*_ = 0, we fixed *b* at the mean over observed entries. We minimised the sum of squared residuals over observed unordered pairs plus 10^−4^ 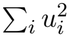. When centring the fitted offsets to zero mean, we absorbed twice their mean into *b* so that the fitted values *b* + *u*_*i*_ + *u*_*j*_ and observed residuals *H*_*ij*_ remained unchanged (Supplementary Note 1; Supplementary Table S4 summarises all mathematical symbols). We stored zeros outside the mask and retained the mask for every subsequent calculation.

A closed path that uses four different pairs is easier to lose to missing data than a path that repeatedly uses one pair. Conversely, a measurement error on a single pair enters repeatedly in the latter path. We correct these effects separately.^20^

To estimate [tr(*H*^2^)]^2^ and tr(*H*^4^) on a sample without filling missing entries with zeros, we multiply the two replicate residual matrices entrywise so that independent measurement errors cancel in expectation between distinct pairs. We then group the observed terms by how many distinct pairs and indices they visit: closed four-step paths through four distinct indices (four pairs), three-index paths that traverse two pairs twice each, products of two distinct pairs in the numerator, and single pairs retraced four times. Each multi-pair sum is weighted by the inverse fraction of all possible motifs of that class observed in *M*, while the single-pair fourth-power term is corrected separately for repeated measurement error as described next (exact trace formulas in Supplementary Note 3). The weights assume that observed products represent their class (Supplementary Note 3). They cannot correct arbitrary patterns of missing data or give a physical interpretation to same-site pairs.

### Removing noise on repeated pairs

When a four-step path retraces a single pair four times, multiplying two replicates does not cancel measurement error because each replicate’s error is squared. To estimate 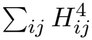, we combine the products and differences of the two replicate residuals on each observed pair so that both signal-by-noise cross-terms and pure fourth-order noise terms cancel, and divide the resulting sum by the fraction of pairs observed in *M*. Because random noise can push this finite-sample sum below zero whereas 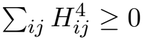, we set negative totals to zero.

Before truncation, each observed term has expectation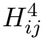 under independent, centred Gaussian errors of equal variance on that pair. Unequal variances between replicates, shared errors between pairs, offset fitting and setting negative sums to zero can bias the estimates. Supplementary Note 4 gives the explicit formula, its full expectation, the sensitivity to truncation in yeast and the corresponding modification of equation (3) for fixed replicate matrices.

### Pooling over draws and standard errors

At each sample size, we averaged the estimated numerator and denominator of equation (2) separately over all *m* draws before dividing to obtain the pooled dimension. We retained every draw in these averages, including small-sample draws whose noisy denominator estimate fell below zero (29.5% of 2,048 yeast draws at 24 genes). In designs with three panels per draw, we first averaged the numerator and denominator over the three panels within each draw. Over *m* draws, we estimated the Monte Carlo standard error of the pooled dimension from the first-order (delta-method) linearisation of this ratio of averages (Supplementary Note 3), taking paired differences over draws whenever comparing two panel designs. All reported standard errors are conditional on the measured datasets: they quantify subsampling precision within a given dataset and exclude variation between independent biological experiments.

### Simulated controls and mode localisation

#### Matched-noise and 24-factor controls

To test GB1 at the replicate noise level of the yeast screen, for each GB1 sample we formed two copies of the measured residuals, added independent symmetric Gaussian noise on observed pairs and refitted the offsets on each copy. The added noise standard deviation equalled the residual standard deviation times 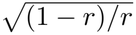, calibrated so that two noisy copies of a noise-free signal match the full-dataset yeast replicate correlation *r* = 0.23516 (the two GB1 copies still share any error present in the original assay). Analysing the original GB1 residuals without added noise gave effective dimensions of 2.45–2.67 over sample sizes and 2.67 for the full matrix (Supplementary Note 3 reports a 15% random pair-thinning test on GB1).

To construct the delocalised 24-factor control, we orthonormalised the columns of a 2,000 × 24 matrix of independent standard normal entries, formed their outer-product matrix and set its diagonal entries to zero (which slightly raises the full-matrix effective dimension above 24). We then applied the exact yeast observation masks, subsampling draws and replicate-noise calibration.

#### Mode localisation and alignment with protein complexes

To extract reproducible leading modes in the cellular datasets, we computed the unit eigenvectors of the symmetrised product of the two replicate residual matrices, ordered by decreasing eigenvalue; for the single-replicate GB1 dataset, we used the unperturbed residual matrix and ordered eigenvectors by absolute eigenvalue. We measured how strongly each unit eigenvector *v* concentrates onto a subset of the *L* sites or genes using its normalised inverse participation ratio 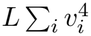, which averages 3*L/*(*L* + 2) for an isotropic random unit vector. In the complete 448-gene K562 dataset, the mean values over the leading three and ten modes were 4.33 and 6.36, respectively.

To test whether the leading *k* modes link subunits of the same macromolecular complex without depending on basis rotations within the *k*-mode subspace, we projected each gene onto the *k* orthonormal modes and took the squared inner product between every pair of genes (the squared off-diagonal weight of the *k*-mode subspace projector). We divided the sum of these squared overlaps over the 1,587 yeast gene pairs annotated to share a protein complex by the corresponding sum over all distinct gene pairs. As a null baseline, we permuted gene labels 2,000 times within joint strata of pair-coverage deciles and quintiles of each gene’s total squared residual strength in both replicates. To verify that complex enrichment reflects shared interaction profiles with external genes rather than direct within-complex measurements, we repeated the offset fit, eigendecomposition and permutations after withholding all 1,399 measured co-complex pairs (for three modes, the central 95% permutation intervals were 0.13–0.61% on the full matrix and 0.12–0.59% with co-complex pairs withheld).

### Panel design and pair prediction

#### Grouped and dispersed panel construction

We linked genes annotated to a common protein complex using the curated catalogue of Costanzo *et al*. ^6^ in yeast and Complex Portal^13^ records (mapped through reviewed UniProt entries and gene symbols) in human cells, defining each connected component of the resulting co-complex network as a group. Among 69 yeast components of at least three genes, 59 contained at least one triangle of three mutually linked genes. In K562, 792 links among 125 complexes yielded 27 eligible triangle-containing components (allowing panel sizes of 12, 18 and 24 genes); in Jurkat, 644 links among 110 complexes yielded 22 eligible components (allowing panels of 12 and 18 genes).

In each of 2,048 paired draws at panel size *n*, we sampled *n* distinct eligible components and one triangle from each, then partitioned the same 3*n* genes into three panels per design: grouped panels each received *n/*3 intact triangles, whereas dispersed panels each received one gene from every triangle. Supplementary Note 5 describes the control analyses, including shuffling group labels before allocation and removing within-triple pairs before fitting, and Supplementary Note 6 records the prespecified human protocol.

### Predicting unmeasured gene pairs

We compared out-of-sample pair prediction between grouped and dispersed gene panels over 512 paired draws per size, evaluating each draw on the same 300 external genes outside the 3*n* genes allocated to that draw’s three panels. For each *n*-gene panel *P* and external set *U*, we fitted and subtracted additive offsets using only measurements in the first replicate within *P* and between *P* and *U*, and denoised the stacked panel and external residual profiles by shrinking their singular values.

From these denoised external-by-panel profiles, we predicted all unmeasured interactions within *U* as a weighted sum of two terms (explicit formula, validation procedure and spectral interpretation in Supplementary Note 6). The first term measures direct profile similarity by comparing how two external genes interact with the same panel gene; the second weights comparisons between distinct panel genes by the observed coupling between those panel genes. We fitted the two scalar weights on pairs measured in the first replicate between *P* and *U* while withholding groups of panel columns to form the predictors, so no pair within *U* ever entered the fit or choice of weights.

This evaluation tests matrix completion on the published interaction scores with the original screen calibration held fixed. For scoring on the second replicate, we projected out exact unpenalised additive offsets separately from the predicted matrix and from the held-out measurements on the same test mask so that purely additive predictions vanish up to machine precision. We measured accuracy by Pearson’s correlation *r* between the two residual vectors (assigning zero when either residual standard deviation fell below 10^−10^), averaged first over the three panels within a draw and then over draws.

## Data availability

The source data are the published GB1 measurements, ^9^ yeast fitness data and complex annotations (Supplementary Table 12), ^6^ yeast paralogues, ^16^ human interaction scores (Supplementary Table 5), ^10^ and the [Complex Portal](https://www.ebi.ac.uk/complexportal/) file `9606.tsv`.^13^ The protein datasets are available under GEO accessions GSE184042 (GRB2 and PSD95) ^17^ and GSE102901 (c-Fos). ^15^ Processed interaction matrices, observation masks and analysis outputs are available from the corresponding author upon reasonable request.

## Code availability

Custom Python scripts used for the analyses and figure generation are available from the corresponding author upon reasonable request.

## Acknowledgements

We thank the authors of the published protein mutagenesis and cellular interaction studies for making their pairwise measurement datasets publicly available.

## Author contributions

G.G. conceived the study, and designed and performed the computational analyses. I.V. verified the calculations and reviewed the data analysis. Both authors contributed equally to deriving the sampling and estimation results and writing the manuscript.

## Competing interests

The authors declare no competing interests.

## Use of artificial intelligence

During the preparation of this manuscript, the authors used Astra 6.3 by OpenAI and Carbon 4 by Google Deepmind to improve the grammar, clarity and readability of text written by the authors. The authors reviewed and edited all suggested changes and take full responsibility for the content of this article.

## Notes

### Competing Interest Statement

The authors have declared no competing interest.

