## Supplementary Information for "Why small gene screens hide the high-dimensional structure of cellular gene interactions"

[1]Brookhaven National Laboratory, Upton, NY, USA [2]Eötvös Loránd University, Budapest, Hungary
[*]Correspondence: gaborgalgoczi@gmail.com


#### Contents



| | | |
|---|---|---|
| **Note 1** | **Physical model, four-pair loops and signless-Laplacian fitting** | **2** |
| 1.1 | Separating one-body fields from two-body couplings | 2 |
| 1.2 | Four-pair square loops cancel local fields, whereas odd cycles fail | 2 |
| 1.3 | Why a one-dimensional thermodynamic coordinate generates a low-rank matrix $H$ | 3 |
| 1.4 | Fitting offsets on incomplete screens: damped signless-Laplacian normal equations and fast solvers | 4 |
| **Note 2** | **Closed lattice walks and exact finite-sample scaling** | **5** |
| 2.1 | Equivalence of the participation ratio and fourth-order closed lattice walks | 5 |
| 2.2 | Why zero self-coupling locks every two- or three-partner matrix to dimension two | 6 |
| 2.3 | Partitioning four-step walks and deriving the exact finite-sample law | 7 |
| 2.4 | Identical-spectrum divergence, Cauchy–Schwarz bounds and the 24-factor control | 8 |
| **Note 3** | **Walk motif reweighting and pooled ratio uncertainty** | **10** |
| 3.1 | Why zero-filling missing pairs shatters low-rank spectra | 10 |
| 3.2 | Exact motif observation fractions and cross-replicate walk estimators | 10 |
| 3.3 | First-order delta-method standard errors for pooled moment ratios | 11 |
| **Note 4** | **Fourth-moment noise correction, yeast sensitivity and paired offset refitting** | **11** |
| 4.1 | Constructive derivation and non-Gaussian expansion of the repeated-pair counter-term | 11 |
| 4.2 | High-replication yeast sensitivity, pure-noise floor and denominator truncation share | 13 |
| 4.3 | Exact paired fixed-matrix sampling law and human offset-refitting control | 14 |
| **Note 5** | **Mode localisation on protein complexes and panel allocation theory** | **15** |
| 5.1 | Unit-sphere random-wave IPR baseline and basis-invariant complex projectors | 15 |
| 5.2 | Exact threefold sample-size collapse in grouped versus dispersed panels | 16 |
| 5.3 | Yeast and human panel controls | 16 |
| **Note 6** | **Panel spectral shrinkage and prediction of unmeasured pairs** | **17** |
| 6.1 | Pre-specified panel training, singular-value shrinkage and group-blocked cross-fitting | 17 |
| 6.2 | Spectral roles of the quadratic and cubic panel contractions | 18 |
| 6.3 | Paired held-out test and cross-replicate signal-normalised error reduction | 18 |
| **Supplementary Figures** | | |
| Fig. S1 | Closed-walk geometry of pairwise interaction screens | 2 |
| Fig. S2 | Refitting individual gene effects makes a small contribution to the rise in dimension | 15 |
| **Supplementary Tables** | | |
| Table S1 | Dependence of the pooled yeast dimension on the repeated-pair term | 13 |
| Table S2 | Panel dimension and prediction of held-out interactions | 19 |
| Table S3 | Paired human offset-refitting control at $n = 24$ genes | 19 |
| Table S4 | Summary of physical and mathematical symbols | 20 |
| **References** | | **21** |

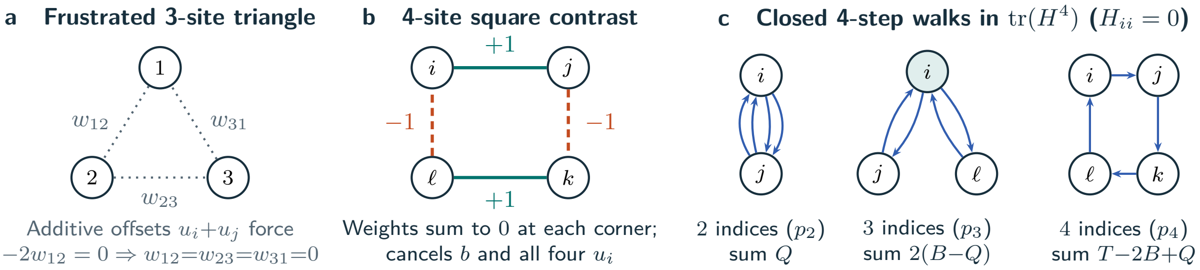


**Supplementary Fig. S1. Closed-walk geometry of pairwise interaction screens.** **a**, Because pairwise measurements add individual offsets ($u_i + u_j$), requiring edge weights $w_{12}, w_{23}, w_{31}$ around a three-site triangle to cancel $u_1, u_2, u_3$ forces $w_{12} = w_{23} = w_{31} = 0$. **b**, Alternating weights $+1$ (solid teal) and $-1$ (dashed rust) around a four-site square sum to zero at every vertex, cancelling $b$ and all four offsets to isolate $(H_{ij} - H_{kj}) - (H_{i\ell} - H_{k\ell})$. **c**, Because $H_{ii} = 0$ forbids self-steps, every closed four-step walk $i \to j \to k \to \ell \to i$ in $\mathrm{tr}(H^4)$ visits either 2 indices (one pair traversed four times, sum $Q$), 3 indices (two pairs meeting at a hub $i$, each traversed twice, sum $2(B - Q)$) or 4 distinct indices (a four-edge square, sum $T - 2B + Q$), surviving uniform $n$-index subsampling with hypergeometric probabilities $p_2 > p_3 > p_4$ (Supplementary Note 2).

### Supplementary Note 1 Physical model, four-pair loops and signless-Laplacian fitting

A central question in biological physics is whether the thousands of microscopic degrees of freedom inside a protein or a living cell collapse onto a few collective coordinates [1–4] or break into many modular subsystems [5–8] (Fig. 1 of the main text). When a small pairwise assay samples $n = 24$ mutations or genes and observes only two or three effective interaction modes (Fig. 2a), two opposite physical mechanisms can produce that result. Many mutations may couple globally to one or two shared thermodynamic coordinates, as throughout a compact folded protein domain (Fig. 1a). Alternatively, the cell may contain dozens of localised interaction modes confined to distinct protein complexes that a 24-gene window rarely samples together (Fig. 1c).

#### 1.1 Separating one-body fields from two-body couplings

To distinguish collective low-rank coupling from modular localisation, we first separate additive individual offsets from specific pairwise couplings (see Supplementary Table S4 for a complete dictionary of symbols). Consider a pool of $L$ mutations or genes, indexed by $i \in \{1, \ldots, L\}$, representing either single amino-acid substitutions inside a protein or single-gene knockdowns or deletions in a cell. An experiment records a symmetric quantitative phenotype $Y_{ij} = Y_{ji}$ (such as log binding enrichment or log double-mutant fitness) for unordered pairs $i \neq j$. Because a site is not paired with itself in a pairwise assay, diagonal entries are absent.

In analogy with an interacting lattice gas or spin system, equation (1) of the main text decomposes any symmetric off-diagonal measurement table $Y_{ij}$ into a common baseline $b$, one-body local fields (partner offsets) $u_i$ acting on every pair containing perturbation $i$, and a symmetric zero-diagonal two-body coupling matrix $H_{ij}$:

$$Y_{ij} = b + u_i + u_j + H_{ij} \qquad (i \neq j, \quad H_{ij} = H_{ji}, \quad H_{ii} = 0). \tag{S1}$$

Physically, $u_i$ represents the average additive offset imparted by perturbation $i$ over its measured partners (for example, a destabilising substitution altering folding free energy, or a slow-growing gene knockdown). The residual $H_{ij}$ represents the two-body departure from additivity on the chosen readout scale when $i$ and $j$ are combined.

#### 1.2 Four-pair square loops cancel local fields, whereas odd cycles fail

Pure two-body coupling can be isolated directly from pairwise data $Y_{ij}$ without knowing $b$, the offsets $u_i$, or single-mutant and wild-type controls. Pick any four distinct perturbations $(i, j, k, \ell)$ whose four corner pairs $(i, j)$, $(k, j)$, $(i, \ell)$ and $(k, \ell)$ are measured, forming a closed four-edge square (plaquette) on the observation graph (Supplementary Fig. S1b). Comparing the effect of replacing $k$ by $i$ over partners $j$ and $\ell$ cancels $b$ and all four offsets term by term:

$$
\begin{aligned}
(Y_{ij} - Y_{kj}) - (Y_{i\ell} - Y_{k\ell}) &= (b + u_i + u_j + H_{ij}) - (b + u_k + u_j + H_{kj}) \\
&\quad - (b + u_i + u_\ell + H_{i\ell}) + (b + u_k + u_\ell + H_{k\ell}) \\
&= (1 - 1 - 1 + 1)b + (1 - 1)u_i + (1 - 1)u_j + (-1 + 1)u_k + (-1 + 1)u_\ell \\
&\quad + (H_{ij} - H_{kj}) - (H_{i\ell} - H_{k\ell}) \\
&= (H_{ij} - H_{kj}) - (H_{i\ell} - H_{k\ell}).
\end{aligned}
\tag{S2}
$$

Every baseline and one-body term drops out identically, whatever values are assigned to $b$ and $u$, directly analogous to four-antenna log-amplitude closure ratios in radio interferometry [21]. Individual entries of $H$, by contrast, depend on the convention fixing $b$ and $u$; in particular, an offset $u_i$ fitted on a finite pairwise sample need not equal a separately assayed single-mutant phenotype.

A four-vertex square is required rather than a three-vertex triangle $(1, 2, 3)$ because pairwise assays add, rather than subtract, individual offsets. In electrical networks or lattice gauge theory, an oriented edge carries a potential *difference* $\phi_i - \phi_j$, so summing around a triangle $(\phi_1 - \phi_2) + (\phi_2 - \phi_3) + (\phi_3 - \phi_1) = 0$ cancels all vertex potentials. In pairwise genetics and mutagenesis, equation (S1) *adds* the two offsets, $u_i + u_j$, because perturbing $i$ and $j$ applies both offsets together. Trying to cancel $u_1, u_2, u_3$ around a triangle with edge weights $w_{12}, w_{23}, w_{31}$ (Supplementary Fig. S1a) requires

$$
w_{12} + w_{31} = 0 \quad (\text{at } 1), \qquad w_{12} + w_{23} = 0 \quad (\text{at } 2), \qquad w_{23} + w_{31} = 0 \quad (\text{at } 3). \tag{S3}
$$

The first two relations give $w_{31} = -w_{12}$ and $w_{23} = -w_{12}$; substituting into the third gives $-2w_{12} = 0$, forcing $w_{12} = w_{23} = w_{31} = 0$. More generally, around any cycle $C_m$ of length $m \geq 3$ with edges $e_1 = \{1, 2\}, \ldots, e_m = \{m, 1\}$ and weights $w_1, \ldots, w_m$, cancelling $u_r$ in $\sum_{r=1}^{m} w_r(u_r + u_{r+1})$ requires $w_r = -w_{r-1}$ at every step, and hence $w_m = (-1)^m w_m$:

- *Even cycles ($m = 2k$, such as $C_4, C_6, C_8$).* Because $(-1)^{2k} = +1$, alternating weights $(+1, -1, \ldots, +1, -1)$ sum to zero in total (cancelling $b$) and at every vertex (cancelling all $2k$ offsets).

- *Odd cycles ($m = 2k + 1$, such as $C_3, C_5$).* Because $(-1)^{2k+1} = -1$, $w_m = -w_m$ forces $w_1 = \cdots = w_m = 0$; equivalently, the $m \times m$ circulant vertex–edge incidence matrix of $C_{2k+1}$ has Fourier eigenvalues $1 + e^{2\pi \mathrm{i} r/(2k+1)}$ $(r = 0, \ldots, 2k)$ whose product is $\det(B_{C_{2k+1}}) = 1^{2k+1} - (-1)^{2k+1} = +2 \neq 0$.

- *Six-edge bowties on sparse non-bipartite graphs.* Two triangles $(v_0, v_1, v_2)$ and $(v_0, v_3, v_4)$ sharing a hub $v_0$ with edge weights $(+1, -1, +1)$ on the first triangle and $(-1, +1, -1)$ on the second have incident weight sums $1 - 1 = 0$ at each outer corner, $1 + 1 - 1 - 1 = 0$ at $v_0$, and total weight 0, cancelling $b$ and all five offsets. Thus equation (S2) is the minimal four-pair offset-free loop contrast.

#### 1.3 Why a one-dimensional thermodynamic coordinate generates a low-rank matrix $H$

Before examining whole cells, consider what equation (S1) predicts for a single cooperative protein domain such as GB1 (Fig. 1a of the main text). In two-state protein thermodynamics [1, 2, 9, 14], individual substitutions additively shift an underlying biophysical coordinate such as folding free energy $G_{ij} = G_0 + \theta_i + \theta_j$, while the assay reads out a smooth nonlinear function $g(G_{ij})$ (such as log folded or bound fraction). Expanding $g(G_0 + \theta_i + \theta_j)$ around $G_0$ up to third order for small shifts separates single-site powers from mixed products $(i \neq j)$:

$$
Y_{ij} \approx g(G_0) + g'(G_0)(\theta_i + \theta_j) + \frac{1}{2} g''(G_0)(\theta_i + \theta_j)^2 + \frac{1}{6} g'''(G_0)(\theta_i + \theta_j)^3
$$

$$
\begin{aligned}
&= g(G_0) + \underbrace{\left[ g'(G_0)\theta_i + \frac{1}{2} g''(G_0)\theta_i^2 + \frac{1}{6} g'''(G_0)\theta_i^3 \right]}_{\text{absorbed into one-body offset } f_i} + \underbrace{\left[ g'(G_0)\theta_j + \frac{1}{2} g''(G_0)\theta_j^2 + \frac{1}{6} g'''(G_0)\theta_j^3 \right]}_{\text{absorbed into one-body offset } f_j} \\
&\quad + \underbrace{g''(G_0)\,\theta_i\theta_j}_{\text{rank-1 outer product}} + \underbrace{\frac{1}{2} g'''(G_0)\big(\theta_i^2\theta_j + \theta_i\theta_j^2\big)}_{\text{rank-2 cubic correction}} \qquad (i \neq j).
\end{aligned}
\tag{S4}
$$

Every unmixed power $\theta_i^m$ depends on a single index, enters the single-site shift $f_i$, and cancels identically around every four-pair square (S2), which isolates $g''(G_0)(\theta_i - \theta_k)(\theta_j - \theta_\ell)$ to leading order (plus a rank-two cubic term near an inflection point where $g''(G_0)$ vanishes). Zeroing the diagonal of a factored matrix and refitting offsets shifts its participation ratio slightly (quantified in equation (S33)), so equation (S4) motivates from first principles why compact folded domains such as GB1, GRB2 SH3 and PSD95 PDZ3 remain low-dimensional ($D_{\text{eff}} \approx 1.1$–$2.7$) with delocalised stability modes ($\text{IPR} = 3.14$ in GB1; Fig. 1a and Table 1) [9, 14, 17], without specifying a mechanistic multi-energy model for GB1. Along an extended one-dimensional coiled-coil interface such as the c-Fos leucine zipper assayed for Fos–Jun binding [15], by contrast, overall dimer stability still couples distant sites while nearby contacts along the helix add further couplings, raising the effective dimension to $D_{\text{eff}} = 10.28$ while leading modes remain extended along the dimer ($\text{IPR} = 2.74$; Fig. 1b and Table 1).

#### 1.4 Fitting offsets on incomplete screens: damped signless-Laplacian normal equations and fast solvers

While four-pair squares cancel $u_i$ locally, constructing the residual matrix $H$ on an incomplete experimental screen requires solving for the best-fit offsets $u = (u_1, \ldots, u_L)^\top$ [18, 19]. Let $M \in \{0,1\}^{L \times L}$ ($M_{ij} = M_{ji}$, $M_{ii} = 0$) be the binary observation mask ($M_{ij} = 1$ if pair $\{i,j\}$ is observed, 0 otherwise), with partner degrees $d_i = \sum_{j=1}^{L} M_{ij}$, observed unordered pair count $|E_M| = \frac{1}{2} \sum_{i,j=1}^{L} M_{ij}$, and observed mean $b = \frac{1}{2|E_M|} \sum_{i,j=1}^{L} M_{ij} Y_{ij}$. Holding $b$ fixed, we minimise the sum of squared residuals over observed unordered pairs plus a quadratic $\ell_2$ penalty $\eta = 10^{-4}$:

$$
\mathcal{J}(u) = \sum_{i<j} M_{ij}\big(Y_{ij} - b - u_i - u_j\big)^2 + \eta \sum_{i=1}^{L} u_i^2 = \frac{1}{2} \sum_{i=1}^{L} \sum_{j=1}^{L} M_{ij}\big(Y_{ij} - b - u_i - u_j\big)^2 + \eta \sum_{i=1}^{L} u_i^2. \tag{S5}
$$

To differentiate $\mathcal{J}(u)$ with respect to a specific component $u_k$, note that $u_k$ enters the double sum both when $i = k$ and when $j = k$. By symmetry ($M_{kj} = M_{jk}$, $Y_{kj} = Y_{jk}$), the two sums are equal:

$$
\begin{aligned}
\frac{\partial \mathcal{J}}{\partial u_k} &= \frac{1}{2} \sum_{j=1}^{L} 2 M_{kj}\big(Y_{kj} - b - u_k - u_j\big)(-1) + \frac{1}{2} \sum_{i=1}^{L} 2 M_{ik}\big(Y_{ik} - b - u_i - u_k\big)(-1) + 2\eta u_k \\
&= -2 \sum_{j=1}^{L} M_{kj}\big(Y_{kj} - b - u_k - u_j\big) + 2\eta u_k = 0.
\end{aligned}
\tag{S6}
$$

Using $\sum_{j=1}^{L} M_{kj} u_k = d_k u_k$, dividing by 2 and writing $\operatorname{diag}(d) = \operatorname{diag}(d_1, \ldots, d_L)$ gives the exact normal equations:

$$
\big[\operatorname{diag}(d) + M + \eta I_L\big] u = g, \qquad g_k = \sum_{j=1}^{L} M_{kj}(Y_{kj} - b). \tag{S7}
$$

Notice the plus sign on $M$. Minimising potential differences $(\phi_k - \phi_j)^2$ in a resistor network produces Kirchhoff's Laplacian $\operatorname{diag}(d) - M$, whose zero mode is a constant shift $\phi_k = c$. Because pairwise assays add offsets $(u_k + u_j)$, equation (S5) produces the *signless graph Laplacian* $Q_M = \operatorname{diag}(d) + M$ [19]. For any $x \in \mathbb{R}^L$,

$$
x^\top \big[\operatorname{diag}(d) + M\big] x = \sum_{k=1}^{L} d_k x_k^2 + \sum_{k,j=1}^{L} M_{kj} x_k x_j = \frac{1}{2} \sum_{k,j=1}^{L} M_{kj}\big(x_k^2 + 2 x_k x_j + x_j^2\big)
$$

$$= \sum_{k<j} M_{kj}(x_k + x_j)^2 \geq 0. \tag{S8}$$

Thus $x^\top Q_M x = 0$ if and only if $x_k = -x_j$ on every observed edge. On any connected component containing an odd cycle (such as a triangle), stepping around the odd cycle forces $x_k = -x_k \implies x_k = 0$, making $Q_M$ strictly positive-definite even at $\eta = 0$. Bipartite components (such as a rectangular query-by-array subgrid with no within-side pairs) admit one staggered null mode ($x_k = +c$ on one part and $-c$ on the other), reflecting $(u_k + c) + (u_j - c) = u_k + u_j$. Adding $\eta I_L$ ($\eta = 10^{-4}$) makes equation (S7) strictly positive-definite on arbitrary masks. After solving equation (S7) for initial offsets $u^{(0)}$ at observed mean $b^{(0)}$, we centre the offsets to zero mean, $u_i = u_i^{(0)} - \bar{u}$ ($\bar{u} = \frac{1}{L}\sum_{\ell=1}^{L} u_\ell^{(0)}$), while absorbing twice their mean into the baseline, $b = b^{(0)} + 2\bar{u}$, so that $b + u_i + u_j = b^{(0)} + u_i^{(0)} + u_j^{(0)}$ and the stored residuals $H_{ij} = Y_{ij} - b - u_i - u_j$ on observed pairs ($M_{ij} = 1$, and 0 elsewhere) preserve the exact normal-equation fitted values. Regularised fitting ($\eta > 0$) can leave an $O(\eta)$ residual on exact additive data (avoided at $\eta = 0$ via minimum-norm least squares when scoring held-out predictions in Supplementary Note 6), whereas every four-pair square (S2) cancels offsets independently of $\eta$.

In two common experimental geometries, exact block algebra reduces the $O(L^3)$ solve in equation (S7) to $O(L^2)$ or $O(Ln^2)$:

1. *Complete off-diagonal matrix ($d_i = L - 1$, $M = \mathbf{1}_L\mathbf{1}_L^\top - I_L$).* Equation (S7) simplifies to $(L - 2 + \eta)u + (\mathbf{1}_L^\top u)\mathbf{1}_L = g$. Because $b$ is the off-diagonal mean, $\mathbf{1}_L^\top g = \sum_{i \neq j}(Y_{ij} - b) = 0$. Left-multiplying by $\mathbf{1}_L^\top$ gives $(2L - 2 + \eta)(\mathbf{1}_L^\top u) = 0 \implies \mathbf{1}_L^\top u = 0$, yielding the closed-form $O(L^2)$ solution $u_i = g_i/(L - 2 + \eta)$.

2. *Panel design ($\{1, \ldots, L\} = P \sqcup U$, $|P| = n \ll L$, $M_{UU} = 0$).* Because no pairs within $U$ are observed during training, the $U \times U$ block of $\mathrm{diag}(d) + M + \eta I_L$ is purely diagonal, $D_{\eta,U} = \mathrm{diag}(d_U) + \eta I_{|U|}$. Eliminating $u_U = D_{\eta,U}^{-1}(g_U - M_{UP}u_P)$ elementwise leaves a small $n \times n$ Schur-complement system $\left[\mathrm{diag}(d_P) + M_{PP} + \eta I_n - M_{UP}^\top D_{\eta,U}^{-1} M_{UP}\right]u_P = g_P - M_{UP}^\top D_{\eta,U}^{-1} g_U$, solvable in $O(Ln^2)$ operations.

### Supplementary Note 2 Closed lattice walks and exact finite-sample scaling

Let $H \in \mathbb{R}^{L \times L}$ ($L \geq 4$) be a real, non-zero symmetric coupling matrix with zero diagonal ($H_{ij} = H_{ji}$, $H_{ii} = 0$). Here we connect the singular-value participation ratio (equation (2) of the main text) to closed lattice walks, prove why $H_{ii} = 0$ pins every non-zero two- or three-index matrix to dimension two, and derive the exact finite-sample scaling law and halfway condition (equations (3) and (4)), the row-strength eigenmode identity (equation (5)), the identical-spectrum divergence of Fig. 3a, the Cauchy–Schwarz bounds of Fig. 3b, and the delocalised 24-factor control of Fig. 2a.

#### 2.1 Equivalence of the participation ratio and fourth-order closed lattice walks

Because $H$ is real and symmetric, it admits an orthonormal eigendecomposition

$$H = \sum_{a=1}^{L} \lambda_a v_a v_a^\top, \qquad v_a^\top v_b = \sum_{i=1}^{L} v_{a,i} v_{b,i} = \delta_{ab}, \tag{S9}$$

with real eigenvalues $\lambda_1, \ldots, \lambda_L \in \mathbb{R}$ and singular values $s_a = |\lambda_a|$. Equation (2) of the main text counts the effective number of active modes via the participation ratio of the squared singular values $s_a^2 = \lambda_a^2$:

$$D_{\mathrm{eff}}(H) = \frac{\left(\sum_{a=1}^{L} s_a^2\right)^2}{\sum_{a=1}^{L} s_a^4} = \frac{\left(\sum_{a=1}^{L} \lambda_a^2\right)^2}{\sum_{a=1}^{L} \lambda_a^4}. \tag{S10}$$

If $m$ orthogonal modes share equal squared strength $\lambda_1^2 = \cdots = \lambda_m^2 = \sigma^2 > 0$ and the remaining $L - m$ eigenvalues vanish, $D_{\mathrm{eff}}(H) = (m\sigma^2)^2/(m\sigma^4) = m$. For $r = \mathrm{rank}(H) \geq 1$, Cauchy–Schwarz gives $\left(\sum_{a=1}^{r} \lambda_a^2\right)^2 \leq r \sum_{a=1}^{r} \lambda_a^4$, so $1 \leq D_{\mathrm{eff}}(H) \leq \mathrm{rank}(H)$.

Evaluating $D_{\mathrm{eff}}(H)$ never requires diagonalising $H$. By orthogonal invariance of the trace, $\mathrm{tr}(H^p) = \sum_{a=1}^{L} \lambda_a^p$. Using $H_{ji} = H_{ij}$, the second and fourth spectral moments sum all closed two-step walks $i \to j \to i$ and closed four-step walks $i \to j \to k \to \ell \to i$ over ordered indices:

$$A \equiv \mathrm{tr}(H^2) = \sum_{i=1}^{L} (H^2)_{ii} = \sum_{i=1}^{L} \sum_{j=1}^{L} H_{ij} H_{ji} = \sum_{i=1}^{L} \sum_{j=1}^{L} H_{ij}^2 = \sum_{a=1}^{L} \lambda_a^2, \tag{S11}$$

$$T \equiv \mathrm{tr}(H^4) = \sum_{i=1}^{L} \sum_{j=1}^{L} \sum_{k=1}^{L} \sum_{\ell=1}^{L} H_{ij} H_{jk} H_{k\ell} H_{\ell i} = \sum_{a=1}^{L} \lambda_a^4. \tag{S12}$$

Thus the full-matrix effective dimension is the closed-walk ratio $D_L \equiv D_{\mathrm{eff}}(H) = A^2/T$. Writing $r_i = \sum_{j=1}^{L} H_{ij}^2$ for the total squared coupling attached to row $i$ (so $\sum_{i=1}^{L} r_i = A$), define the row-concentration and single-pair fourth-moment sums

$$B \equiv \sum_{i=1}^{L} r_i^2 = \sum_{i=1}^{L} \left( \sum_{j=1}^{L} H_{ij}^2 \right)^2, \qquad Q \equiv \sum_{i=1}^{L} \sum_{j=1}^{L} H_{ij}^4. \tag{S13}$$

#### 2.2 Why zero self-coupling locks every two- or three-partner matrix to dimension two

Zero self-coupling ($H_{ii} = 0$) distinguishes pairwise interaction matrices from ordinary covariance matrices by forcing the eigenvalues of $H$ to sum to zero:

$$\sum_{a=1}^{L} \lambda_a = \mathrm{tr}(H) = \sum_{i=1}^{L} H_{ii} = 0. \tag{S14}$$

A non-zero symmetric zero-diagonal matrix can therefore never have rank one: any non-zero eigenvalue requires at least one eigenvalue of opposite sign, forcing $\mathrm{rank}(H) \geq 2$. Even stronger, on $L = 2$ or $L = 3$ indices, no closed walk can visit four distinct indices, and $D_{\mathrm{eff}}(H) = 2$ holds identically for *every* non-zero matrix in this class, even when $\mathrm{rank}(H) = 3$:

- *Two partners ($L = 2$).* Any non-zero symmetric zero-diagonal $2 \times 2$ matrix has the form $H = \left(\begin{smallmatrix} 0 & h \\ h & 0 \end{smallmatrix}\right)$ with $h \neq 0$. Its eigenvalues $+h$ and $-h$ give $D_{\mathrm{eff}}(H) = (h^2 + h^2)^2/(h^4 + h^4) = 4h^4/(2h^4) = 2$.

- *Three partners ($L = 3$).* Let $H$ be any non-zero $3 \times 3$ symmetric matrix with $H_{11} = H_{22} = H_{33} = 0$ (for example, the uniform triangle $H_{12} = H_{23} = H_{31} = 1$, which has rank three and eigenvalues $+2, -1, -1$). By equation (S14), $\lambda_3 = -(\lambda_1 + \lambda_2)$ with $(\lambda_1, \lambda_2) \neq (0, 0)$. Expanding $\sum_{a=1}^{3} \lambda_a^2$ and $\sum_{a=1}^{3} \lambda_a^4$ explicitly via $(\lambda_1 + \lambda_2)^4 = \lambda_1^4 + 4\lambda_1^3\lambda_2 + 6\lambda_1^2\lambda_2^2 + 4\lambda_1\lambda_2^3 + \lambda_2^4$ gives

  $$\lambda_1^2 + \lambda_2^2 + \lambda_3^2 = \lambda_1^2 + \lambda_2^2 + (\lambda_1 + \lambda_2)^2 = 2\left(\lambda_1^2 + \lambda_1\lambda_2 + \lambda_2^2\right), \tag{S15}$$

  $$\begin{aligned} \lambda_1^4 + \lambda_2^4 + \lambda_3^4 &= \lambda_1^4 + \lambda_2^4 + (\lambda_1 + \lambda_2)^4 \\ &= 2\lambda_1^4 + 4\lambda_1^3\lambda_2 + 6\lambda_1^2\lambda_2^2 + 4\lambda_1\lambda_2^3 + 2\lambda_2^4 \\ &= 2\left(\lambda_1^4 + 2\lambda_1^3\lambda_2 + 3\lambda_1^2\lambda_2^2 + 2\lambda_1\lambda_2^3 + \lambda_2^4\right). \end{aligned} \tag{S16}$$

  Because $\lambda_1^2 + \lambda_1\lambda_2 + \lambda_2^2 = \left(\lambda_1 + \frac{1}{2}\lambda_2\right)^2 + \frac{3}{4}\lambda_2^2 > 0$, squaring this quadratic factor yields

  $$\left(\lambda_1^2 + \lambda_1\lambda_2 + \lambda_2^2\right)^2 = \lambda_1^4 + \lambda_1^2\lambda_2^2 + \lambda_2^4 + 2\lambda_1^3\lambda_2 + 2\lambda_1^2\lambda_2^2 + 2\lambda_1\lambda_2^3 = \lambda_1^4 + 2\lambda_1^3\lambda_2 + 3\lambda_1^2\lambda_2^2 + 2\lambda_1\lambda_2^3 + \lambda_2^4. \tag{S17}$$

  Dividing the square of equation (S15) by equation (S16) cancels $(\lambda_1^2 + \lambda_1\lambda_2 + \lambda_2^2)^2$ identically:

  $$D_{\mathrm{eff}}(H) = \frac{4\left(\lambda_1^2 + \lambda_1\lambda_2 + \lambda_2^2\right)^2}{2\left(\lambda_1^2 + \lambda_1\lambda_2 + \lambda_2^2\right)^2} = 2. \tag{S18}$$

This identity explains why $\mathcal{D}(n)$ approaches the baseline 2 whenever a localised coupling matrix activates only two or three partners inside a small sample. For $L \geq 4$, $D_{\mathrm{eff}}(H)$ can lie either above or below 2: the $4 \times 4$ complete off-diagonal matrix ($K_4$ adjacency matrix) has eigenvalues $3, -1, -1, -1$ and $D_{\mathrm{eff}} = 144/84 = 12/7 < 2$. Conversely, fitting $b$ and $L$ offsets $u_i$ does not cap $D_{\mathrm{eff}}(H)$ at $L - 2$ for $L \geq 5$: on a 5-site tight-binding ring with nearest-neighbour hopping $+1$ and next-nearest-neighbour hopping $-1$, every row already sums to $1 - 1 - 1 + 1 = 0$ ($b = 0$, $u_i = 0$) while Bloch waves $v_{r,j} = e^{2\pi \mathrm{i} r j/5}/\sqrt{5}$ give eigenvalues $0, +\sqrt{5}, +\sqrt{5}, -\sqrt{5}, -\sqrt{5}$ and $D_{\mathrm{eff}} = 20^2/100 = 4 > 5 - 2$.

#### 2.3 Partitioning four-step walks and deriving the exact finite-sample law

Draw a subset $\mathcal{S} \subset \{1, \ldots, L\}$ of $n$ distinct indices ($4 \leq n \leq L$) uniformly at random without replacement, and retain the $n \times n$ principal submatrix $H_n$ without refitting offsets, with moments $A_n = \sum_{i,j \in \mathcal{S}} H_{ij}^2$ and $T_n = \mathrm{tr}(H_n^4) = \sum_{i,j,k,\ell \in \mathcal{S}} H_{ij} H_{jk} H_{k\ell} H_{\ell i}$. Using falling factorials $(n)_m = n(n-1) \cdots (n-m+1)$, the probability that any fixed set of $m$ distinct indices all belong to $\mathcal{S}$ is $p_m = (n)_m/(L)_m$:

$$p_2 = \frac{n(n-1)}{L(L-1)}, \qquad p_3 = \frac{n(n-1)(n-2)}{L(L-1)(L-2)}, \qquad p_4 = \frac{n(n-1)(n-2)(n-3)}{L(L-1)(L-2)(L-3)}. \tag{S19}$$

When $n \ll L$, $p_4 \sim (n/L)^4$ is far smaller than $p_3 \sim (n/L)^3$ and $p_2 \sim (n/L)^2$. Because each product in $T_n$ or $A_n^2$ survives in the subsample if and only if every distinct index in that product lies in $\mathcal{S}$, we partition the full-matrix sums $T$ and $A^2$ (over ordered indices) by the number of distinct indices visited.

**Partition of $T = \sum_{i,j,k,\ell} H_{ij} H_{jk} H_{k\ell} H_{\ell i}$ (Supplementary Fig. S1c).** Because $H_{uu} = 0$, consecutive indices along the walk never coincide ($i \neq j$, $j \neq k$, $k \neq \ell$, $\ell \neq i$). Only the two opposite index pairs, $(i, k)$ and $(j, \ell)$, can be equal or distinct:

1. *Both opposite pairs coincide ($k = i$ and $\ell = j$, 2 distinct indices).* The walk retraces a single pair four times, $i \to j \to i \to j \to i$, contributing $\sum_{i \neq j} H_{ij}^4 = Q$.

2. *Exactly one opposite pair coincides (3 distinct indices).* In the first subcase ($k = i$ while $\ell \neq j$), the walk $i \to j \to i \to \ell \to i$ ($j \neq i$, $\ell \neq i$, $\ell \neq j$) pivots through hub $i$ with weight $H_{ij}^2 H_{i\ell}^2$. Summing over $\ell \neq j$ subtracts the $\ell = j$ diagonal from the square of the row sum:

   $$\sum_{i=1}^{L} \sum_{j \neq \ell} H_{ij}^2 H_{i\ell}^2 = \sum_{i=1}^{L} \left[ \left( \sum_{j=1}^{L} H_{ij}^2 \right)^2 - \sum_{j=1}^{L} H_{ij}^4 \right] = B - Q. \tag{S20}$$

   In the second disjoint subcase ($\ell = j$ while $k \neq i$), relabelling $j \leftrightarrow i$ and $k \leftrightarrow \ell$ gives the exact same sum $B - Q$, so the two three-index wedge subcases contribute $2(B - Q)$.

3. *Neither opposite pair coincides ($k \neq i$ and $\ell \neq j$, 4 distinct indices).* Together with the four consecutive inequalities, all $\binom{4}{2} = 6$ index pairs among $(i, j, k, \ell)$ differ, leaving $T - Q - 2(B - Q) = T - 2B + Q$.

**Partition of $A^2 = \sum_{i \neq j} \sum_{k \neq \ell} H_{ij}^2 H_{k\ell}^2$.** Grouping ordered edge pairs by $|\{i, j\} \cup \{k, \ell\}|$ gives:

1. *Two distinct indices ($\{k, \ell\} = \{i, j\}$).* Each ordered pair $(i, j)$ ($i \neq j$) matches $(k, \ell) = (i, j)$ and $(k, \ell) = (j, i)$, contributing $2 \sum_{i \neq j} H_{ij}^4 = 2Q$.

2. *Three distinct indices ($|\{i, j\} \cap \{k, \ell\}| = 1$).* Two ordered pairs share exactly one endpoint in four disjoint ways: $(k = i, \ell \neq j)$, $(k = j, \ell \neq i)$, $(\ell = i, k \neq j)$ and $(\ell = j, k \neq i)$. By symmetry $H_{ji}^2 = H_{ij}^2$, each sum equals $B - Q$, contributing $4(B - Q)$.

3. *Four distinct indices ($\{i, j\} \cap \{k, \ell\} = \emptyset$).* Subtracting the two- and three-index terms leaves $A^2 - 2Q - 4(B - Q) = A^2 - 4B + 2Q$.

Multiplying each class by its survival probability $p_2, p_3, p_4$ yields the exact subsample moment expectations:

$$\mathbb{E}[T_n] = p_2 Q + 2p_3(B - Q) + p_4(T - 2B + Q), \tag{S21}$$

$$\mathbb{E}[A_n^2] = 2p_2 Q + 4p_3(B - Q) + p_4(A^2 - 4B + 2Q). \tag{S22}$$

Because the two- and three-index coefficients $(2, 4)$ in $\mathbb{E}[A_n^2]$ are *exactly twice* $(1, 2)$ in $\mathbb{E}[T_n]$, subtracting $2\mathbb{E}[T_n]$ from $\mathbb{E}[A_n^2]$ eliminates every contribution from two or three indices while simultaneously cancelling $-4B + 2Q$ inside the $p_4$ bracket:

$$\begin{aligned}
\mathbb{E}[A_n^2] - 2\mathbb{E}[T_n] &= (2 - 2)p_2 Q + (4 - 4)p_3(B - Q) + p_4\big[(A^2 - 4B + 2Q) - 2(T - 2B + Q)\big] \\
&= p_4(A^2 - 2T).
\end{aligned} \tag{S23}$$

For $4 \le n \le L$ and $H \ne 0$, $p_4 > 0$ and $T > 0$. Dividing equation (S21) by $p_4 T$ gives

$$\frac{\mathbb{E}[T_n]}{p_4 T} = 1 + 2\left(\frac{p_3}{p_4} - 1\right)\frac{B}{T} + \left(\frac{p_2}{p_4} - 2\frac{p_3}{p_4} + 1\right)\frac{Q}{T} = 1 + a_n\frac{B}{T} + b_n\frac{Q}{T}. \tag{S24}$$

Substituting $p_3/p_4 = (L-3)/(n-3)$ and $p_2/p_4 = (L-2)(L-3)/[(n-2)(n-3)]$ from equation (S19) simplifies the rational factors $a_n$ and $b_n$ step by step:

$$a_n = 2\left(\frac{L - 3}{n - 3} - 1\right) = \frac{2(L - n)}{n - 3}, \tag{S25}$$

$$\begin{aligned}
b_n &= \frac{(L - 2)(L - 3) - 2(L - 3)(n - 2) + (n - 2)(n - 3)}{(n - 2)(n - 3)} \\
&= \frac{(L - 3)\big[(L - 2) - (n - 2)\big] - (n - 2)\big[(L - 3) - (n - 3)\big]}{(n - 2)(n - 3)} \\
&= \frac{(L - 3)(L - n) - (n - 2)(L - n)}{(n - 2)(n - 3)} = \frac{(L - n)(L - n - 1)}{(n - 2)(n - 3)}.
\end{aligned} \tag{S26}$$

Dividing equation (S23) by $\mathbb{E}[T_n]$ and using $(A^2 - 2T)/T = D_L - 2$ yields equation (3) of the main text:

$$\mathcal{D}(n) \equiv \frac{\mathbb{E}[A_n^2]}{\mathbb{E}[T_n]} = 2 + \frac{D_L - 2}{1 + a_n B/T + b_n Q/T}. \tag{S27}$$

At $n = L$, $a_L = b_L = 0$ gives $\mathcal{D}(L) = D_L$; at $n = 2$ or $3$, $p_4 = 0$ in equation (S23) gives $\mathcal{D}(2) = \mathcal{D}(3) = 2$. Pooling numerator and denominator separately over subsets weights each non-zero submatrix $H_n$ proportionally to $T_n$ (while any all-zero submatrix contributes zero to both sums), placing $\mathcal{D}(n)$ strictly between 2 and $D_L$ whenever $4 \le n < L$ and $D_L \ne 2$. Exhaustive enumeration over all 21,294 subsets for 24 random zero-diagonal symmetric matrices of sizes $L \in \{5, \ldots, 12\}$ confirms equations (S21), (S22) and (S27) to floating-point machine precision ($\sim 10^{-15}$).

For $D_L \ne 2$, the fraction of the transition from 2 to $D_L$ recovered at sample size $n$ is $(\mathcal{D}(n) - 2)/(D_L - 2) = (1 + a_n B/T + b_n Q/T)^{-1}$. For $D_L > 2$, $\mathcal{D}(n)$ reaches at least halfway from 2 to $D_L$ precisely when

$$a_n\frac{B}{T} + b_n\frac{Q}{T} \le 1, \tag{S28}$$

which is equation (4) of the main text. When $1 \ll n \ll L$, $a_n \simeq 2L/n$ decays as $1/n$ whereas $b_n \simeq (L/n)^2$ decays as $1/n^2$, so single-pair concentration $Q/T$ falls off faster with $n$ than row concentration $B/T$.

#### 2.4 Identical-spectrum divergence, Cauchy–Schwarz bounds and the 24-factor control

Substituting the eigendecomposition (S9) into $r_i = (H^2)_{ii}$ yields equation (5) of the main text and expresses $B$ in terms of eigenmode coordinates:

$$r_i = (H^2)_{ii} = \sum_{a=1}^{L} \lambda_a^2 v_{a,i}^2, \qquad B = \sum_{i=1}^{L} r_i^2 = \sum_{a,b=1}^{L} \lambda_a^2 \lambda_b^2 \sum_{i=1}^{L} v_{a,i}^2 v_{b,i}^2. \tag{S29}$$

Diagonal terms ($a = b$) contain individual mode inverse participation ratios $\sum_i v_{a,i}^4$, while off-diagonal terms ($a \neq b$) measure spatial overlap among distinct modes. The eigenvalue spectrum $\{\lambda_a\}$ alone therefore leaves $B/T$ and $Q/T$ undetermined. Three consequences explain the theoretical curves in Figs. 2a and 3a,b:

**1. Identical-spectrum matrices with opposite sampling curves (Fig. 3a).** Form $H \in \mathbb{R}^{2000 \times 2000}$ as the block-diagonal direct sum of 20 disconnected $100 \times 100$ blocks, each of the bipartite outer-product form

$$H_{\text{block}} = \begin{pmatrix} 0 & vv^\top \\ vv^\top & 0 \end{pmatrix}, \qquad v \in \mathbb{R}^{50}, \quad v^\top v = 1, \quad \sum_{i=1}^{50} v_i = 0. \tag{S30}$$

Because $\sum_i v_i = 0$, all full-matrix row sums vanish ($b = 0, u_i = 0$). Every unit vector $v$ gives each block orthonormal eigenvectors $(v, \pm v)/\sqrt{2}$ with eigenvalues $\pm 1$ and 98 zeros; over all 20 blocks, $H$ always has 40 unit singular values ($A = T = 40$, $D_L = 40$). Set $v_i^2 = w/6$ on six indices of each 50-index half-block and $v_i^2 = (1 - w)/44$ on the remaining 44 indices (alternating signs within each even subset so $\sum_i v_i = 0$). Then $r_i = v_i^2$ on every index, giving

$$\kappa(w) = \sum_{i=1}^{50} v_i^4 = \frac{w^2}{6} + \frac{(1 - w)^2}{44}, \qquad \frac{B}{T} = \kappa(w), \qquad \frac{Q}{T} = \kappa(w)^2. \tag{S31}$$

- *Evenly spread ($w = 0.12$, $v_i^2 = 1/50$).* $\kappa(0.12) = 0.02$ and $Q/T = 4 \times 10^{-4}$. At $n = 120$ ($a_{120} = 3760/117 \approx 32.1368$, $b_{120} = 1880 \times 1879/(118 \times 117) \approx 255.8685$), equation (S27) gives $\mathcal{D}(120) = 23.78$ (23.74 over 20,000 draws when refitting offsets), and equation (S28) crosses halfway dimension 21 between $n = 94$ (20.893) and $n = 95$ (21.021).

- *Concentrated ($w = 0.90$, six indices per half-block carry $90\%$ of squared weight).* $\kappa(0.90) = 0.81/6 + 0.01/44 \approx 0.135227$ and $Q/T \approx 0.018286$. At $n = 120$, $\mathcal{D}(120) = 5.79$ (5.75 with refitted offsets), and halfway dimension 21 is reached only between $n = 494$ (20.989) and $n = 495$ (21.019)—a 5.2-fold increase in required sample size with zero change in the eigenvalue spectrum.

**2. Parameter-free Cauchy–Schwarz upper bounds (Fig. 3b).** Over the $L$ row sums, Cauchy–Schwarz gives $A^2 = \left(\sum_{i=1}^L 1 \cdot r_i\right)^2 \leq L \sum_{i=1}^L r_i^2 = LB$, so $B/T \geq D_L/L$. Over the at most $L - 1$ non-zero off-diagonal entries of row $i$, $r_i^2 = \left(\sum_{j \neq i} 1 \cdot H_{ij}^2\right)^2 \leq (L - 1) \sum_{j \neq i} H_{ij}^4$; summing over $i$ gives $Q \geq B/(L - 1)$. Because $a_n, b_n \geq 0$, substituting these lower bounds into equation (S27) yields nested parameter-free upper bounds for $D_L > 2$:

$$\mathcal{D}(n) \leq 2 + \frac{D_L - 2}{1 + [a_n + b_n/(L - 1)](B/T)} \leq 2 + \frac{D_L - 2}{1 + [a_n + b_n/(L - 1)](D_L/L)} \qquad (D_L > 2), \tag{S32}$$

with inequalities reversed when $D_L < 2$. On the 2,000-gene yeast dataset ($D_L = 34.87$, full-dataset estimate $\widehat{B}/\widehat{T} = 0.10036$, giving $A^2/B \approx 347$ effective rows), at $n = 378$ the dimension-alone dashed curve gives 30.56, whereas keeping row strengths lowers the solid curve to 19.59 (observed refitted sample estimate: $19.24 \pm 0.20$ over 1,024 draws).

**3. Delocalised 24-factor control (Fig. 2a).** When $F_{24} \in \mathbb{R}^{L \times R}$ ($L = 2{,}000$, $R = 24$) has $R$ Haar-orthonormal columns ($F_{24}^\top F_{24} = I_R$), the projector $\Pi = F_{24} F_{24}^\top$ has $R$ unit eigenvalues, $L - R$ zeros, and mean diagonal $\rho = R/L = 0.012$. Under the uniform-diagonal mean-field shift $\widetilde{H} = \Pi - \rho I_L$ for zeroing the diagonal, $\widetilde{H}$ has $R$ eigenvalues $1 - \rho$ and $L - R$ background eigenvalues $-\rho$ (checking $\operatorname{tr} \widetilde{H} = R(1 - \rho) - (L - R)\rho = 0$), yielding $A(\widetilde{H}) = R(1 - \rho)$, $T(\widetilde{H}) = R(1 - \rho)(1 - 3\rho + 3\rho^2)$ and

$$D_L(\widetilde{H}) = \frac{R(1 - \rho)}{1 - 3\rho + 3\rho^2} = 24.59 \qquad (R = 24,\ \rho = 0.012), \tag{S33}$$

matching the observed full-matrix value 24.63. Because delocalised Haar modes satisfy $B/T \approx R/L$ and $Q/T \approx 3R/L^2$, equation (S27) reduces to $\mathcal{D}_{\text{deloc}}(n) \approx 2 + (R - 2)/(1 + 2R/n + 3R/n^2)$, predicting 17.66 at $n = 120$ (observed: 17.89) and showing that even delocalised $R$-mode systems require $n \gtrsim 2R$ perturbations to approach $R$.

### Supplementary Note 3 Walk motif reweighting and pooled ratio uncertainty

Empirical screens combine missing pairs with measurement noise. Here we show why evaluating $D_{\text{eff}}$ directly on zero-filled incomplete matrices produces severe upward spectral distortion, derive the exact mask-coverage fractions and motif-reweighted cross-replicate estimators described in Methods [20], and derive the delta-method standard error for pooled estimates.

#### 3.1 Why zero-filling missing pairs shatters low-rank spectra

Suppose each off-diagonal entry of $H$ is observed independently with probability $p$ and missing entries are filled with zeros ($H_{\text{obs}} = M \odot H$). In $\text{tr}(H_{\text{obs}}^2)$, a two-step walk $M_{ij}H_{ij}^2$ requires only one pair $\{i,j\}$ to be observed (probability $p$), so $[\text{tr}(H_{\text{obs}}^2)]^2$ scales as $p^2A^2$. By contrast, a closed four-index square $M_{ij}M_{jk}M_{k\ell}M_{\ell i}H_{ij}H_{jk}H_{k\ell}H_{\ell i}$ in $\text{tr}(H_{\text{obs}}^4)$ requires all four distinct pairs around the square to be observed simultaneously, surviving only with probability $p^4$ (whereas three-index wedges scale as $p^2$ and single-pair retraces as $p$). At $p = 0.15$, $p^4 = 5.06 \times 10^{-4}$ is 44-fold smaller than $p^2 = 0.0225$: zero-filling suppresses coherent four-site loops relative to single-edge energy and shatters a low-rank spectrum into spurious bulk modes. On the first 600 GB1 substitutions with simulated paired Gaussian noise at $r = 0.4283$ (unthinned $D_{\text{eff}} = 3.14$), retaining 15% of pairs at random over 20 draws inflates the raw pooled ratio $\sum_s S_s^2 / \sum_s V_s$ to 84.21, whereas equation (S38) below restores 3.21.

#### 3.2 Exact motif observation fractions and cross-replicate walk estimators

Let $X$ and $Z$ be two symmetric residual matrices sharing a binary observation mask $M$ ($M_{ii} = 0$) of size $n$, with diagonal and unobserved entries set to zero. Including both orientations of each observed pair, define the empirical cross-replicate sums

$$P_{ij} = X_{ij}Z_{ij}, \qquad S = \sum_{i,j=1}^{n} P_{ij}, \qquad R = \sum_{i=1}^{n} \left( \sum_{j=1}^{n} P_{ij} \right)^2, \tag{S34}$$

$$C = \sum_{i,j=1}^{n} P_{ij}^2, \qquad V = \text{tr}\big[(XZ^\top)^2\big] = \sum_{i,j,k,\ell=1}^{n} X_{ij}Z_{jk}X_{k\ell}Z_{\ell i}, \tag{S35}$$

where $Z_{jk} = Z_{kj}$ and $Z_{\ell i} = Z_{i\ell}$ by symmetry. Applying the opposite-index partition of Supplementary Note 2 to $V$ isolates four-index square walks as $V - 2R + C$, three-index wedges as $2(R - C)$, and two-index single-pair retraces as $C$, while $S^2 - 2C$ isolates products of two distinct unordered pairs in $S^2$. When $X = Z = H$ on a complete matrix, $S = A$, $R = B$, $C = Q$ and $V = T$.

To count the exact fraction of each motif class observed on an arbitrary deterministic mask $M$, evaluate equations (S34)–(S35) at $X = Z = M$ (using $M_{ij}^2 = M_{ij}$ and $\sum_j M_{ij} = d_i$) and divide by the complete-graph count on $N = n(n-1)$ ordered off-diagonal entries:

$$\begin{aligned}
\pi_4 &= \left.\frac{V - 2R + C}{(n)_4}\right|_M = \frac{\text{tr}(M^4) - 2\sum_i d_i^2 + \sum_i d_i}{n(n-1)(n-2)(n-3)}, \qquad \pi_2 = \left.\frac{2(R - C)}{2(n)_3}\right|_M = \frac{\sum_i d_i(d_i - 1)}{n(n-1)(n-2)}, \\
\pi_1 &= \left.\frac{C}{N}\right|_M = \frac{\sum_i d_i}{n(n-1)}, \qquad \pi_{11} = \left.\frac{S^2 - 2C}{N^2 - 2N}\right|_M = \frac{(\sum_i d_i)^2 - 2\sum_i d_i}{n(n-1)\big[n(n-1) - 2\big]}.
\end{aligned} \tag{S36}$$

When observed entries $X_{ij} = H_{ij} + u_{ij}$ and $Z_{ij} = H_{ij} + v_{ij}$ carry zero-mean errors independent between replicates and among distinct unordered pairs, $\mathbb{E}[P_{ij}] = H_{ij}^2$ is free of second-order variance bias; every four-index term in $V - 2R + C$ factors over four distinct replicate-pair variables ($\mathbb{E}[X_{ij}Z_{jk}X_{k\ell}Z_{\ell i}] = H_{ij}H_{jk}H_{k\ell}H_{\ell i}$); and every three-index wedge in $2(R - C)$ or distinct-pair product in $S^2 - 2C$ factors over two distinct unordered pairs ($\mathbb{E}[P_{e_1}P_{e_2}] = H_{e_1}^2 H_{e_2}^2$). Only the single-pair retrace sum $C$ squares noise on the same pair.

With $q$ denoting the repeated-pair fourth-moment estimate derived in Supplementary Note 4, dividing each motif class by its exact observation fraction yields the corrected moment estimators used in Methods alongside the row-concentration estimator $\widehat{B}$:

$$\widehat{E} = \frac{S^2 - 2C}{\pi_{11}} + 2q, \qquad \widehat{B} = \frac{R - C}{\pi_2} + q, \tag{S37}$$

$$\widehat{T} = \frac{V - 2R + C}{\pi_4} + \frac{2(R - C)}{\pi_2} + q. \tag{S38}$$

Here $\widehat{E}$ estimates $A_n^2$ and requires positive coverage fractions $(\pi_4, \pi_2, \pi_1, \pi_{11})$. Assigning one weight per motif class assumes that observed products represent missing products in that class; for GB1, where two substitutions at the same residue position cannot co-occur in one molecule, equation (S38) adjusts for unmeasured entries without giving physical meaning to same-site pairs.

##### 3.3 First-order delta-method standard errors for pooled moment ratios

Over $m$ random draws $s = 1, \ldots, m$ at sample size $n$, write $\overline{E} = \frac{1}{m}\sum_{s=1}^m \widehat{E}_s$, $\overline{T} = \frac{1}{m}\sum_{s=1}^m \widehat{T}_s$ and $D = \overline{E}/\overline{T}$. Expanding $\overline{E} = \mu_E + \delta E$ and $\overline{T} = \mu_T + \delta T$ to first order around conditional expectations $(\mu_E, \mu_T)$ with $\mathcal{D} = \mu_E/\mu_T$ gives

$$\begin{aligned} D - \mathcal{D} &= \frac{\mu_E + \delta E}{\mu_T(1 + \delta T/\mu_T)} - \frac{\mu_E}{\mu_T} = \frac{\delta E - \mathcal{D}\,\delta T}{\mu_T} + O(m^{-1}) \\ &= \frac{1}{m}\sum_{s=1}^m \frac{\widehat{E}_s - \mathcal{D}\widehat{T}_s}{\mu_T} + O(m^{-1}). \end{aligned} \tag{S39}$$

Replacing $(\mathcal{D}, \mu_T)$ by their plug-in sample values $(D, \overline{T})$ yields zero-mean linearised draw contributions ($\sum_{s=1}^m h_s = 0$):

$$h_s = \frac{\widehat{E}_s - D\widehat{T}_s}{\overline{T}}, \qquad \mathrm{se}_{\mathrm{MC}}(D) = \frac{\mathrm{sd}(h_s)}{\sqrt{m}} = \sqrt{\frac{1}{m(m-1)}\sum_{s=1}^m h_s^2}. \tag{S40}$$

In three-panel designs, $(\widehat{E}_s, \widehat{T}_s)$ first average the three panels within draw $s$. For paired comparisons on identical gene draws (such as dispersed versus grouped panels or refitted versus fixed offsets), taking the sample standard deviation of the paired differences $h_s^{(1)} - h_s^{(2)}$ divided by $\sqrt{m}$ preserves covariance from shared genes. This first-order ratio expansion becomes inaccurate if $\overline{T}$ lies near zero relative to its standard error.

#### Supplementary Note 4 Fourth-moment noise correction, yeast sensitivity and paired offset refitting

Here we construct the fourth-moment repeated-pair counter-term described in Methods step by step and derive its exact non-Gaussian expectation, evaluate estimator sensitivity over high-replication yeast draws (Supplementary Table S1), and derive the paired fixed-matrix generalisation of equation (3) explaining the human offset-refitting control (Supplementary Fig. S2 and Supplementary Table S3).

##### 4.1 Constructive derivation and non-Gaussian expansion of the repeated-pair counter-term

Consider two replicate residual measurements on a single observed pair, $x = h + u$ and $z = h + v$, where $u$ and $v$ are independent zero-mean errors ($\mathbb{E}[u] = \mathbb{E}[v] = 0$) with variances $a = \mathbb{E}[u^2]$ and $b = \mathbb{E}[v^2]$, third central moments (unnormalised skewnesses) $\mu_{3,u} = \mathbb{E}[u^3]$ and $\mu_{3,v} = \mathbb{E}[v^3]$, and fourth cumulants (unnormalised excess kurtoses) $\kappa_{4,u} = \mathbb{E}[u^4] - 3a^2$ and $\kappa_{4,v} = \mathbb{E}[v^4] - 3b^2$. Although $\mathbb{E}[xz] = h^2$ is unbiased, squaring $p = xz$ on a single-pair retrace produces two unwanted noise-bias terms:

$$\mathbb{E}[x^2 z^2] = \mathbb{E}[(h+u)^2]\,\mathbb{E}[(h+v)^2] = (h^2+a)(h^2+b) = h^4 + (a+b)h^2 + ab. \tag{S41}$$

To cancel both the signal-times-noise cross term $(a+b)h^2$ and the fourth-moment Wick variance product $ab$ without knowing $h$, $a$ or $b$ in advance, evaluate two auxiliary fourth-degree polynomials on $(x, z)$ using independence of $u$ and $v$:

1. Multiply $xz$ by $x^2 + z^2$, using $\mathbb{E}[x^3] = \mathbb{E}[(h+u)^3] = h^3 + 3ah + \mu_{3,u}$ and $\mathbb{E}[z] = h$:

$$\begin{aligned}
\mathbb{E}\big[xz(x^2+z^2)\big] &= \mathbb{E}[x^3]\,\mathbb{E}[z] + \mathbb{E}[x]\,\mathbb{E}[z^3] \\
&= (h^3 + 3ah + \mu_{3,u})h + h(h^3 + 3bh + \mu_{3,v}) \\
&= 2h^4 + 3(a+b)h^2 + h(\mu_{3,u} + \mu_{3,v}).
\end{aligned} \tag{S42}$$

2. Take the fourth power of the replicate difference $(x-z)^4 = (u-v)^4$, in which the signal $h$ cancels identically and odd cross-expectations $\mathbb{E}[u^3]\mathbb{E}[v] = \mathbb{E}[u]\mathbb{E}[v^3] = 0$ vanish:

$$\begin{aligned}
\mathbb{E}\big[(x-z)^4\big] &= \mathbb{E}[u^4] + 6\mathbb{E}[u^2]\mathbb{E}[v^2] + \mathbb{E}[v^4] \\
&= (3a^2 + \kappa_{4,u}) + 6ab + (3b^2 + \kappa_{4,v}) \\
&= 3(a^2 + 2ab + b^2) + \kappa_{4,u} + \kappa_{4,v}.
\end{aligned} \tag{S43}$$

Now form the linear combination $f(x,z) = c_1 x^2 z^2 + c_2 xz(x^2+z^2) + c_3 (x-z)^4$ and fix $(c_1, c_2, c_3)$ step by step:

- Cancelling $(a+b)h^2$ for all $(h, a, b)$ requires $c_1 + 3c_2 = 0 \implies c_1 = -3c_2$.
- Normalising the $h^4$ coefficient to unity requires $c_1 + 2c_2 = -c_2 = 1 \implies c_2 = -1$ and $c_1 = 3$, leaving variance product $+3ab$.
- When $a = b$ (matched replicate variances), $3(a^2 + 2ab + b^2) = 12a^2 = 12ab$, so setting $c_3 = -3/12 = -1/4$ cancels $+3ab$ completely.

Summing $f(X_{ij}, Z_{ij})$ over observed pairs and truncating at zero yields the repeated-pair estimator used in Methods:

$$f(x,z) = 3x^2z^2 - xz(x^2+z^2) - \tfrac{1}{4}(x-z)^4, \tag{S44}$$

$$q_0 = \sum_{i,j=1}^{n} f(X_{ij}, Z_{ij}), \qquad q = \frac{\max(0, q_0)}{\pi_1}. \tag{S45}$$

Combining equations (S41)–(S43) with $3ab - \tfrac{3}{4}(a^2 + 2ab + b^2) = -\tfrac{3}{4}(a-b)^2$ gives the exact non-Gaussian expectation before truncation:

$$\mathbb{E}\big[f(x,z)\big] = h^4 - \tfrac{3}{4}(a-b)^2 - h(\mu_{3,u} + \mu_{3,v}) - \tfrac{1}{4}(\kappa_{4,u} + \kappa_{4,v}). \tag{S46}$$

Notice that the quadratic noise cross-term $(a+b)h^2$ cancels identically for *any* independent zero-mean noise distribution, even with unequal variances and non-zero skewness or kurtosis, while for centred Gaussian errors of equal variance per pair ($a = b$, $\mu_3 = \kappa_4 = 0$) all three nuisance terms vanish even when error variance differs among pairs. Fitting shared offsets induces weak entrywise dependencies, and systematic errors shared between reciprocal crosses affect multi-pair paths as well.

Two noise-calibration formulas in Methods follow directly from independent zero-mean errors. First, adding independent errors of variance $\sigma_\varepsilon^2$ to two copies of a signal of variance $\sigma_H^2$ yields replicate

**Supplementary Table S1. Dependence of the pooled yeast dimension on the repeated-pair term over common random draws.** Values are evaluated on identical random gene subsets of the 2,000-gene yeast log-fitness dataset $\ln(W_{AB} + 0.02)$ matching Fig. 2 of the main text. The primary estimator ($D_+$) truncates negative $q_0$ to zero within each draw ($[q_0]_+/\pi_1$); the second ($D_0$) retains signed $q_0/\pi_1$; the third ($D_C$) uses the unadjusted fourth-order product $C/\pi_1$. Parentheses give conditional Monte Carlo standard errors; $z(\overline{T}_0) = \overline{T}_0/\mathrm{se}(\overline{T}_0)$ measures pooled signed-denominator separation from zero, and the last column reports $(\overline{T}_+ - \overline{T}_0)/\overline{T}_+$ from equation (S47).

| Genes $n$ | Draws $m$ | $[q_0]_+/\pi_1$ ($D_+$) | Signed $q_0/\pi_1$ ($D_0$) | $C/\pi_1$ ($D_C$) | $q_0 < 0$ | $z(\overline{T}_0)$ | $(\overline{T}_+ - \overline{T}_0)/\overline{T}_+$ |
| ---: | ---: | ---: | ---: | ---: | ---: | ---: | ---: |
| 24 | 2,048 | 2.34 (0.080) | 2.86 (0.489) | 2.27 (0.060) | 78.3% | 1.6 | 60.6% |
| 36 | 2,048 | 2.83 (0.098) | 4.20 (0.866) | 2.63 (0.061) | 72.1% | 2.5 | 62.4% |
| 54 | 2,048 | 4.02 (0.111) | 6.86 (0.965) | 3.56 (0.074) | 67.2% | 4.7 | 58.3% |
| 78 | 2,048 | 5.30 (0.135) | 8.09 (0.619) | 4.53 (0.086) | 63.1% | 8.6 | 45.9% |
| 120 | 2,048 | 8.21 (0.138) | 10.83 (0.352) | 6.86 (0.087) | 55.9% | 20.0 | 29.7% |
| 240 | 2,048 | 14.17 (0.145) | 15.80 (0.198) | 12.30 (0.107) | 58.1% | 47.7 | 11.8% |
| 378 | 1,024 | 19.24 (0.203) | 20.24 (0.230) | 17.48 (0.164) | 65.3% | 49.9 | 5.5% |
| 600 | 512 | 24.14 (0.275) | 24.68 (0.289) | 22.86 (0.243) | 74.2% | 51.9 | 2.4% |
| 900 | 256 | 28.24 (0.288) | 28.52 (0.294) | 27.36 (0.269) | 84.4% | 53.0 | 1.1% |
| 1,045 | 256 | 29.98 (0.273) | 30.21 (0.277) | 29.22 (0.258) | 88.3% | 64.7 | 0.8% |
| 1,500 | 128 | 32.49 (0.242) | 32.61 (0.245) | 32.05 (0.235) | 97.7% | 74.8 | 0.4% |
| 2,000 | 1 | 34.87 (—) | 34.95 (—) | 34.58 (—) | 100.0% | — | 0.2% |

correlation $r = \sigma_H^2/(\sigma_H^2 + \sigma_\varepsilon^2)$, so matching the full-dataset yeast correlation $r = 0.23516$ on GB1 requires $\sigma_\varepsilon = \sigma_H\sqrt{(1-r)/r}$. Second, for GRB2 SH3 and PSD95 PDZ3 [17], where published archives report mean fitness $y_e = h_e + \eta_e$ ($\eta_e \sim \mathcal{N}(0, \sigma_e^2)$) and standard error $\sigma_e$, forming antithetic pseudo-replicates $y_e \pm d_e$ ($d_e = \sigma_e z_e$, independent random signs $z_e \in \{\pm 1\}$) gives $P_e = y_e^2 - \sigma_e^2$ ($\mathbb{E}[P_e] = h_e^2$) and leaves multi-edge products unbiased over independent edges. On single-edge retraces, however, equation (S44) evaluates to $f(y_e + d_e, y_e - d_e) = y_e^4 - 6y_e^2 d_e^2 + d_e^4$, which has expectation $(h_e^4 + 6h_e^2\sigma_e^2 + 3\sigma_e^4) - 6(h_e^2 + \sigma_e^2)\sigma_e^2 + \sigma_e^4 = h_e^4 - 2\sigma_e^4$ (or $h^4 - 2\sum_r (a_r\sigma_r)^4$ prior to offset fitting when averaging independent double mutants with weights $a_r$). Averaging each pseudo-replicate over position pairs covered by at least three double mutants yielded 1,282 abundance (folding proxy) and 1,540 GAB2-binding pairs over 56 positions for GRB2 SH3, and 569 abundance and 575 CRIPT-binding pairs over 84 positions for PSD95 PDZ3 (where every measured pair touches at least one of eight focal positions, leaving the remaining $76 \times 76$ position block unmeasured), giving exploratory corrected dimensions 2.39, 1.61, 1.62 and 1.12, respectively.

#### 4.2 High-replication yeast sensitivity, pure-noise floor and denominator truncation share

In equations (S37)–(S38), $q$ enters $\widehat{E}$ with weight 2 and $\widehat{T}$ with weight 1. Whenever $\overline{T} > 0$ and $D > 2$, increasing $q$ pulls $D$ downward towards 2, whereas omitting non-negative truncation when $q_0 < 0$ shrinks the pooled denominator and inflates variance at the smallest sample sizes. Under pure zero-signal Gaussian noise ($H = 0$) with equal replicate variances and no offset refitting, all multi-pair expectations vanish and $\mathbb{E}[q_0] = 0$, so truncating $q_0$ at zero yields $\mathbb{E}[[q_0]_+] > 0$ and a pooled population ratio $2\mathbb{E}[[q_0]_+]/\mathbb{E}[[q_0]_+] = 2$ even though no signal modes are active. With offset refitting on random 24-gene yeast observation masks over 32,768 pure Gaussian-noise draws, the pooled ratio is $1.92 \pm 0.15$ (and $1.87 \pm 0.24$ using signed $q_0$), showing that an estimate near two at $n = 24$ cannot by itself distinguish two active modes from measurement noise. Individual draws with negative $\widehat{T}$ are retained in every pooled sum (29.5% of 2,048 yeast draws at $n = 24$ under $D_+$ and 61.3% under $D_0$).

On identical draws, let $(D_+, \overline{T}_+)$ and $(D_0, \overline{T}_0)$ denote the pooled estimates using $[q_0]_+$ and signed $q_0$. Because replacing $q_0/\pi_1$ by $[q_0]_+/\pi_1$ adds twice as much to $\widehat{E}$ as to $\widehat{T}$ even on incomplete masks, $\overline{E}_+ - 2\overline{T}_+ = \overline{E}_0 - 2\overline{T}_0$, giving the exact denominator truncation-share identity

$$\frac{\overline{T}_+ - \overline{T}_0}{\overline{T}_+} = 1 - \frac{D_+ - 2}{D_0 - 2}. \tag{S47}$$

Supplementary Table S1 evaluates all three estimators over high-replication common draws ($m =$

2,048 for $n \leq 240$). At $n = 24$, all three estimators lie between 2.27 and 2.86. At $n = 78$, 2,048 draws give $D_0 = 8.09 \pm 0.62$ versus $D_+ = 5.30 \pm 0.13$ ($z(\overline{T}_0) = 8.6$, truncation share 45.9%). By $n = 378$ and $n = 1{,}045$, single-pair retraces contribute an $O(1/n^2)$ fraction of $\overline{T}_+$, so truncation accounts for only 5.5% and 0.8% of the denominator (30.21 versus 29.98 at $n = 1{,}045$). On the full 2,000-gene log-fitness dataset, heavy-tailed noise among weak background pairs gives $q_0 = -901.60$ ($q = 0$, $D_+ = 34.87$, $D_0 = 34.95$). On the multiplicative fitness-deviation scale $\varepsilon = W_{AB} - W_A W_B$, $q_0 > 0$ on the full dataset ($D_+ = D_0 = 30.69$, $D_C = 30.62$), and truncation share is only 28.7% at $n = 24$ ($2.77 \pm 0.077$ versus $3.08 \pm 0.124$), 9.6% at $n = 78$ (6.78 versus 7.28), and $< 0.2\%$ for $n \geq 378$. Thus, while absolute yeast dimension depends on the phenotype scale, the tenfold divergence between yeast and GB1 from $n = 24$ to $n \geq 1{,}045$ holds for every estimator and scale.

#### 4.3 Exact paired fixed-matrix sampling law and human offset-refitting control

To test directly whether refitting an offset $u_i$ for every gene in each sample accounts for the rise in dimension (Supplementary Fig. S2), let $X$ and $Z$ be two fixed, complete, symmetric, zero-diagonal residual matrices on $L$ indices ($\pi_4 = \pi_2 = \pi_1 = \pi_{11} = 1$), and draw a uniform $n \times n$ principal submatrix $(X_n, Z_n)$ without refitting offsets. Taking expectations purely over subsets $\mathcal{S}$ (requiring no statistical noise assumptions) and writing $q^+ = [q_0]_+$, equations (S37)–(S38) reduce on complete matrices to

$$\widehat{E} = S^2 - 2C + 2q^+, \qquad \widehat{T} = V - C + q^+, \qquad \widehat{B} = R - C + q^+. \tag{S48}$$

In $V = \sum_{i,j,k,\ell} X_{ij} Z_{jk} X_{k\ell} Z_{\ell i}$, setting $i = k$ gives $R$, setting $j = \ell$ gives $R$, and their intersection ($i = k$ and $j = \ell$) gives $C$. Repeating the subset-inclusion partition of Supplementary Note 2 gives

$$\mathbb{E}[V_n - C_n] = p_4(V - 2R + C) + 2p_3(R - C), \tag{S49}$$

$$\mathbb{E}[S_n^2 - 2V_n] = p_4(S^2 - 2V), \tag{S50}$$

where $q_n^+$ cancels identically from $\widehat{E}_n - 2\widehat{T}_n = S_n^2 - 2V_n$ even after truncation. Meanwhile, $q_{0,n} = \sum_{i,j \in \mathcal{S}} f(X_{ij}, Z_{ij})$ sums over single pairs, so $\mathbb{E}[q_{0,n}] = p_2 q_0$, and convexity of $x \mapsto \max(0, x)$ gives by Jensen's inequality

$$\delta_n \equiv \mathbb{E}\big[[q_{0,n}]_+\big] - p_2[q_0]_+ \geq 0. \tag{S51}$$

Substituting $V - 2R + C = \widehat{T} - 2\widehat{B} + q^+$ and $R - C = \widehat{B} - q^+$ into equation (S49) and adding $\mathbb{E}[[q_{0,n}]_+] = p_2 q^+ + \delta_n$ yields, with $a_n, b_n$ from equations (S25)–(S26),

$$\mathbb{E}[\widehat{T}_n] = p_4\big(\widehat{T} + a_n \widehat{B} + b_n q^+\big) + \delta_n, \tag{S52}$$

$$\frac{\mathbb{E}[\widehat{E}_n]}{\mathbb{E}[\widehat{T}_n]} = 2 + \frac{\widehat{E} - 2\widehat{T}}{\widehat{T} + a_n \widehat{B} + b_n q^+ + \delta_n / p_4}. \tag{S53}$$

Without truncation ($\delta_n = 0$, replacing $q^+$ by $q_0$), equation (S53) is exact for any paired matrices $(X, Z)$, and when $X = Z = H$ it reduces to equation (S27) (equation (3) of the main text).

Over 1,024 common draws at $n \in \{24, 36, 54, 78, 120, 180, 240, 300, 378\}$ (plus 448 for the 448-gene K562 dataset) on the complete human CRISPRi datasets [10], we analysed each gene subset twice: once restricting the full-matrix residuals without refitting, and once refitting offsets per replicate using only pairs within the subset (holding the published single-gene score calibration fixed). For the mean of the two K562 replicates $(X + Z)/2$, fixed-offset samples followed equation (S27) (Supplementary Fig. S2a), but averaging still leaves measurement noise in the matrix: over all 448 K562 genes, the replicate-mean matrix gave dimension 34.31 versus 11.84 from cross-replicate products (78.23 versus 20.08 over all 378 Jurkat genes). In Supplementary Fig. S2a, the teal reference curve evaluates equation (S53) at $\delta_n = 0$ using full-dataset paired moments $(\widehat{E}, \widehat{T}, \widehat{B}, q^+)$ (5.05 in K562 and 5.08 in Jurkat at $n = 24$, versus refitted 4.92 and 4.93; in Jurkat, 1,024 draws gave 4.93 at $n = 24$, consistent with 4.89 over 2,048 draws in Fig. 2a of the main text; omitting truncation changes the refitted K562 paired curve by 0.01 at $n = 24$ and $< 0.001$ for $n \geq 78$). Comparing refitted and fixed-offset residuals on identical subsets isolates the effect of refitting $u_i$

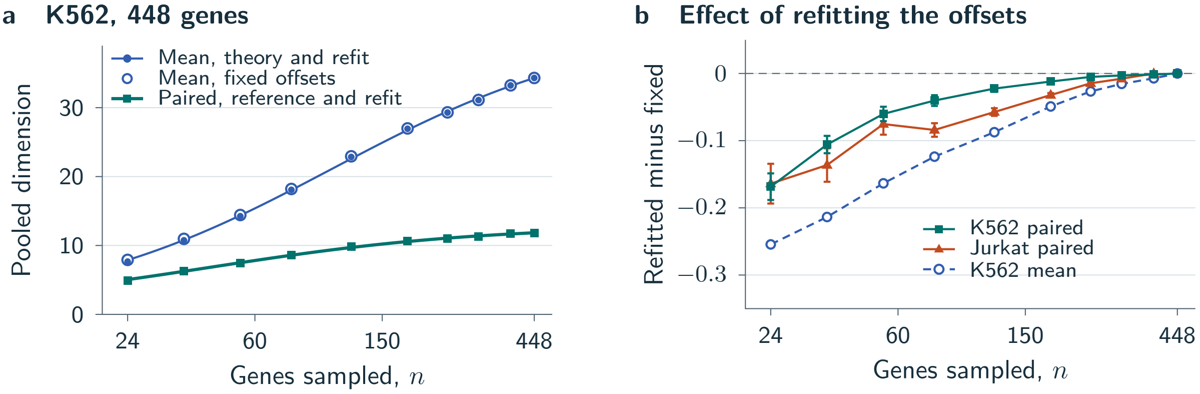


**Supplementary Fig. S2. Refitting individual gene effects makes a small contribution to the rise in dimension.** **a**, K562, 448 genes. The blue line gives equation (S27) (equation (3) of the main text) for the mean of the replicate residuals. Open and filled circles show samples with fixed and refitted offsets, respectively. The teal line evaluates equation (S53) at $\delta_n = 0$ using full-dataset paired estimates. Squares show refitted paired estimates. **b**, Paired difference on the same gene subsets in K562 and Jurkat. Bars in **b** show one Monte Carlo standard error over 1,024 draws per size for the paired estimates. The difference vanishes by construction at the full size of each dataset.

from both $\delta_n$ and sampling fluctuations (Supplementary Fig. S2b and Supplementary Table S3): at $n = 24$, refitting shifts the paired dimension by $-0.169 \pm 0.020$ in K562 ($L = 448$, total rise 6.92), $-0.069 \pm 0.024$ in K562 ($L = 378$) and $-0.164 \pm 0.030$ in Jurkat ($L = 378$, total rise 15.15), accounting for only 2.4%, 1.5% and 1.1% of the respective rises to full-dataset dimension (11.84, 9.10 and 20.08) and remaining smaller than 0.09 at every sampled size from $n = 54$ onwards.

### Supplementary Note 5 Mode localisation on protein complexes and panel allocation theory

Equation (3) of the main text shows that slow growth of $\mathcal{D}(n)$ in small assays stems from localisation of coupling weight. Here we derive the isotropic unit-sphere inverse participation ratio (IPR) baseline and the orthogonal rotation invariance of the co-complex subspace projector in Fig. 4 of the main text, prove the exact threefold sample-size collapse of grouped versus dispersed panels under a block-complex model, and report the yeast and human panel controls for Fig. 5a–c of the main text.

#### 5.1 Unit-sphere random-wave IPR baseline and basis-invariant complex projectors

For any normalised mode $v \in \mathbb{R}^L$ ($\sum_{i=1}^{L} v_i^2 = 1$), localisation over the $L$ perturbations is measured by the normalised inverse participation ratio $\mathrm{IPR}(v) = L \sum_{i=1}^{L} v_i^4$ [11]. A uniform extended wave ($v_i = 1/\sqrt{L}$) has $\mathrm{IPR} = 1$, whereas a mode supported uniformly on a complex of $s$ genes ($v_i = 1/\sqrt{s}$ on $s$ indices, 0 elsewhere) has $\mathrm{IPR} = L/s$ (for example, $L/s \approx 33$ for $s \approx 60$ inside $L = 2{,}000$). To derive the exact expectation for an isotropic random direction on the unit sphere $\mathbb{S}^{L-1}$, draw $g = (g_1, \ldots, g_L)^\top$ with independent standard normal entries $g_i \sim \mathcal{N}(0, 1)$ ($\mathbb{E}[g_i^2] = 1$, $\mathbb{E}[g_i^4] = 3$) and write $g = \rho_g v$ with radius $\rho_g = \|g\|_2$. By spherical symmetry of the standard Gaussian density, $v$ is uniform on $\mathbb{S}^{L-1}$ and statistically independent of $\rho_g$. Hence $3 = \mathbb{E}[g_i^4] = \mathbb{E}[\rho_g^4 v_i^4] = \mathbb{E}[\rho_g^4]\,\mathbb{E}[v_i^4]$, where expanding $\rho_g^4$ into $L$ diagonal and $L(L-1)$ off-diagonal terms gives

$$\mathbb{E}[\rho_g^4] = \mathbb{E}\left[\left(\sum_{i=1}^{L} g_i^2\right)^2\right] = \sum_{i=1}^{L} \mathbb{E}[g_i^4] + \sum_{i \neq j} \mathbb{E}[g_i^2]\,\mathbb{E}[g_j^2] = 3L + L(L-1) = L(L+2). \tag{S54}$$

Solving $\mathbb{E}[v_i^4] = 3/[L(L+2)]$ and summing over all $L$ coordinates yields the exact isotropic random-direction expectation:

$$\mathbb{E}\big[\mathrm{IPR}(v)\big] = L \sum_{i=1}^{L} \mathbb{E}[v_i^4] = \frac{3L}{L+2} \xrightarrow{L \to \infty} 3. \tag{S55}$$

Over the three leading modes (using unperturbed residuals for GB1 and the symmetrised cross-replicate product $(XZ^\top + ZX^\top)/2$ for the cellular and c-Fos datasets, whose complete-matrix expectation $H^2$ shares the eigenvectors of $H$ ordered by $\lambda_a^2$ while avoiding diagonal noise-variance inflation), mean IPR is 3.14 in GB1 and 2.74 in the c-Fos leucine zipper (6.17 and 3.79 over ten modes), compared with 33.51 in yeast (26.55 over ten modes; 5.24 and 5.37 over three modes and 6.11 and 6.81 over ten modes in the matched 378-gene K562 and Jurkat datasets; 4.33 and 6.36 in the 448-gene K562 dataset; Table 1 and Fig. 4a of the main text).

To test whether leading cellular modes align with physical protein complexes [6, 12] without basis ambiguity when eigenvalues are nearly degenerate, stack the leading $k$ orthonormal eigenvectors into $V_k = [v_1, \ldots, v_k] \in \mathbb{R}^{L \times k}$ and form the rank-$k$ projector $P^{(k)} = V_k V_k^\top$ ($P_{ij}^{(k)} = \sum_{a=1}^{k} v_{a,i} v_{a,j}$). Rotating $V_k \mapsto V_k O$ by any orthogonal $O \in \mathbb{R}^{k \times k}$ ($OO^\top = I_k$) leaves $(V_k O)(V_k O)^\top = V_k V_k^\top = P^{(k)}$ unchanged, so the co-complex off-diagonal projector weight $\sum_{(i,j) \in \mathcal{A}} (P_{ij}^{(k)})^2 / \sum_{i<j} (P_{ij}^{(k)})^2$ in Fig. 4b of the main text (3.02% using all yeast pairs and 3.59% after withholding all 1,399 measured co-complex pairs before fitting at $k = 3$, versus 0.30% [middle 95%, 0.13–0.61%] over 2,000 coverage- and energy-stratified permutations on the full matrix and 0.28% [0.12–0.59%] when recomputing strata on the withheld fit) depends strictly on the $k$-dimensional leading subspace.

#### 5.2 Exact threefold sample-size collapse in grouped versus dispersed panels

Suppose each complex group carries one shared external interaction profile with other groups: for genes $i, j$ in groups $g(i), g(j)$, let $H_{ij} = \Omega_{g(i),g(j)}$ for a symmetric between-group matrix $\Omega$ with $\Omega_{gg} = 0$ (zero within-group residual). Consider dividing $3n$ genes ($n$ divisible by 3) into three $n$-gene panels in two ways (Fig. 5a of the main text):

1. *Dispersed panel (*1 *gene from each of $n$ distinct groups $S$).* The panel matrix $H_{\text{disp}} = \Omega_{S,S}$ samples $n$ distinct rows and columns of $\Omega$, achieving pooled dimension $\mathcal{D}_{\text{disp}}(n)$.

2. *Grouped panel (*3 *genes from each of $n/3$ groups $R$).* Every row and column of $\Omega_{R,R}$ is repeated three times as a Kronecker product with $\mathbf{1}_3 \mathbf{1}_3^\top$, where $\mathbf{1}_3 = (1, 1, 1)^\top$:

   $$H_{\text{grp}} = \Omega_{R,R} \otimes (\mathbf{1}_3 \mathbf{1}_3^\top). \tag{S56}$$

   Because $\mathbf{1}_3 \mathbf{1}_3^\top$ has eigenvalues $3, 0, 0$, every non-zero singular value of $\Omega_{R,R}$ triples (alongside $2n/3$ zeros), multiplying both $A^2 = (\sum_a s_a^2)^2$ and $T = \sum_a s_a^4$ by $3^4 = 81$. The factor $3^4$ cancels identically on every draw and in the pooled ratio:

   $$D_{\text{eff}}(H_{\text{grp}}) = \frac{3^4 \left(\sum_a s_a^2\right)^2}{3^4 \sum_a s_a^4} = D_{\text{eff}}(\Omega_{R,R}), \qquad \mathcal{D}_{\text{grp}}(n) = \mathcal{D}_{\text{disp}}\left(\frac{n}{3}\right). \tag{S57}$$

Distinct groups can themselves have correlated profiles, so group count need not equal $D_{\text{eff}}$. Moreover, equation (3) describes random gene subsets; whether dispersing genes beats grouping them depends on how complexes interact. If genes interacted mainly within their own complex and weakly with other complexes, keeping triples together would give the higher dimension, so dispersed panels win only when subunits of a complex share similar interactions with the rest of the cell.

#### 5.3 Yeast and human panel controls

In the co-complex network [6, 13], edges link genes whose products share an annotated complex, and connected components define disjoint groups. Drawing at most one triangle of three mutually linked genes per component prevents any gene from entering multiple groups, and each paired draw partitions the exact same $3n$ genes into three grouped panels ($n/3$ triples per panel) and three dispersed panels ($n$ groups per panel).

Over 2,048 paired draws on the yeast log-fitness dataset (Fig. 5b of the main text and Supplementary Table S2), pooled dimension rose from 2.06 (grouped) to 3.14 (dispersed) at $n = 24$ (paired difference s.e. 0.047), from 2.38 to 4.43 at $n = 36$ (0.046), and from 2.78 to 5.88 at $n = 48$ (0.041, difference $+3.10$, or 2.76 to 5.84 reproducible modes per 1,000 measured pairs). Four controls tested alternative explanations at $n = 48$:

1. *Direct interactions within triples.* Omitting the $3 \times 3$ diagonal triple blocks from both grouped and dispersed panel matrices before fitting offsets widened the separation to 2.07 (grouped) versus 5.84 (dispersed), whereas shuffling group labels among the 144 genes before allocation gave 4.23 and 4.19 (difference $-0.04 \pm 0.050$).

2. *Observation mask alignment.* Intersecting the observation masks of paired grouped and dispersed panels to equalise the exact matrix positions of available entries gave 2.77 and 5.80.

3. *Phenotype scale and fourth-power truncation.* Using the multiplicative deviation $\varepsilon = W_{AB} - W_A W_B$ gave 3.63 and 6.83 under $[q_0]_+/\pi_1$ (3.63 and 6.84 under signed $q_0/\pi_1$, difference $+3.21 \pm 0.034$). On the log-fitness scale, signed $q_0/\pi_1$ gave 2.79 and 6.12 (difference $+3.33 \pm 0.048$), and unadjusted $C/\pi_1$ gave 2.73 and 5.06 (difference $+2.33 \pm 0.034$).

4. *Single-group leave-out.* Leaving out one eligible yeast group at a time gave paired differences between 2.02 and 3.90.

In the pre-specified human CRISPRi tests [10, 13] (2,048 paired draws; Fig. 5c of the main text and Supplementary Table S2), dispersion raised pooled dimension at every eligible size (14.13 to 15.67 modes per 1,000 measured pairs in K562 at $n = 24$, and 15.97 to 26.30 in Jurkat at $n = 18$). Omitting the same $3 \times 3$ diagonal block positions before fitting left gains of $+0.97 \pm 0.032$ in K562 at $n = 24$ (3.33 to 4.30) and $+0.53 \pm 0.052$ in Jurkat at $n = 18$ (3.43 to 3.95), whereas shuffling group labels reduced those gains to $+0.027 \pm 0.030$ and $+0.005 \pm 0.018$.

### Supplementary Note 6 Panel spectral shrinkage and prediction of unmeasured pairs

Here we detail the pre-specified panel training, singular-value shrinkage and group-blocked cross-validation procedure for the unmeasured-pair predictor in Methods, derive the distinct spectral roles of its quadratic ($\Lambda^2$) and cubic ($\Lambda^3$) contractions, contrast individual pair signs with matrix eigenvalue signs, and report the complete paired out-of-sample comparison (Supplementary Table S2) alongside cross-replicate signal-normalised error reduction.

#### 6.1 Pre-specified panel training, singular-value shrinkage and group-blocked cross-fitting

Let $P$ ($|P| = n$) denote the $n$-gene panel and $U$ ($|U| = 300$) the external genes outside all three panels of a draw. On each panel, equation (S7) is fitted strictly to pairs measured in the first replicate in $(P \times P) \cup (U \times P)$ (including transposes $P \times U$, excluding the diagonal), withholding all $\binom{300}{2} = 44{,}850$ external pairs $U \times U$, with training root-mean-square residual $s_0$. Stacking the $(n + |U|) \times n$ panel block and denoting its singular values by $\sigma_1, \ldots, \sigma_n$, we apply Wiener singular-value shrinkage above a scale-adaptive noise threshold inspired by the $(1 + \sqrt{\beta})$ Marchenko–Pastur bulk upper edge at aspect ratio $\beta = n/(n + |U|)$ [22]:

$$M_{\text{pan}} = \begin{pmatrix} H_{PP} \\ H_{UP} \end{pmatrix}, \qquad \tau = \text{median}_a(\sigma_a) \left( 1 + \sqrt{\frac{n}{n + |U|}} \right), \qquad \sigma_a \longmapsto \max\left( 0, \frac{\sigma_a^2 - \tau^2}{\sigma_a} \right). \tag{S58}$$

Because symmetry of $H_{PP}$ and shared offset fitting create weak entrywise dependencies, $\tau$ serves as a fixed deterministic shrinkage rule. Retaining the bottom $|U|$ rows of the reconstructed matrix defines the denoised profile matrix $F \in \mathbb{R}^{|U| \times n}$, from which we predict unmeasured interactions within $U$:

$$\widehat{Z}_{UU} = \frac{w_1}{n} F F^\top + \frac{w_2}{n^2 s_0} F H_{PP} F^\top. \tag{S59}$$

To fit $(w_1, w_2)$ without touching any pair within $U$, we divide the distinct complex groups represented in $P$ into $\min(4, |\text{groups}|)$ folds. Holding out validation panel columns $P_{\text{val}}$ and retaining the remaining $m = |P_{\text{tr}}|$ training panel columns $P_{\text{tr}}$, we apply equation (S58) to $(H_{P,P_{\text{tr}}}; H_{U,P_{\text{tr}}})$ to obtain shrunk blocks $F_U$ and $F_{\text{val}}$, forming two out-of-fold predictors on observed entries of $U \times P_{\text{val}}$:

$$\frac{1}{m} F_U F_{\text{val}}^\top, \qquad \frac{1}{m^2 s_0} F_U H_{P_{\text{tr}},P_{\text{tr}}} F_{\text{val}}^\top. \tag{S60}$$

Over all observed entries $\Omega_{U \times P}$ of $U \times P$, each assembled feature is normalised by its root-mean-square magnitude (returning zero predictions if both scales fall below $10^{-11}$), internal fourfold cross-validation selects the quadratic $\ell_2$ penalty minimising squared error against $H_{UP}$ from $\{0.05, 0.25, 1, 4\}|\Omega_{U \times P}|$, and $(w_1, w_2)$ are refitted on $\Omega_{U \times P}$. The complex-grouping rule, eligible sizes and equation (S59) predictor were specified before accessing Complex Portal human annotations or extracting the 448-gene K562 dataset.

#### 6.2 Spectral roles of the quadratic and cubic panel contractions

The two contractions in equation (S59) play complementary spectral roles on an indefinite zero-diagonal interaction matrix. Write a rank-$r$ symmetric interaction matrix as $H = \Phi \Lambda \Phi^\top$ ($\Phi \in \mathbb{R}^{L \times r}$, $\Phi^\top \Phi = I_r$, $\Lambda = \operatorname{diag}(\lambda_1, \ldots, \lambda_r)$), so $H_{PP} = \Phi_P \Lambda \Phi_P^\top$, $H_{UP} = \Phi_U \Lambda \Phi_P^\top$ and $H_{UU} = \Phi_U \Lambda \Phi_U^\top$. When $n \geq r$ and panel genes sample the active modes approximately isotropically ($\Phi_P^\top \Phi_P \simeq (n/L) I_r$) with $F \simeq H_{UP}$, the two contractions evaluate to

$$\frac{1}{n} F F^\top \simeq \frac{1}{n} \Phi_U \Lambda \big(\Phi_P^\top \Phi_P\big) \Lambda \Phi_U^\top \simeq \frac{1}{L} \Phi_U \Lambda^2 \Phi_U^\top, \tag{S61}$$

$$\frac{1}{n^2 s_0} F H_{PP} F^\top \simeq \frac{1}{n^2 s_0} \Phi_U \Lambda \big(\Phi_P^\top \Phi_P\big) \Lambda \big(\Phi_P^\top \Phi_P\big) \Lambda \Phi_U^\top \simeq \frac{1}{L^2 s_0} \Phi_U \Lambda^3 \Phi_U^\top. \tag{S62}$$

The quadratic contraction multiplies only two noisy blocks (giving lower variance and capturing direct partner-profile similarity) and weights modes by $\lambda_a^2 > 0$, whereas the cubic contraction routes comparisons through within-panel couplings $H_{PP}$ and weights modes by $\lambda_a^3$, preserving eigenvalue signs ($\operatorname{sgn}(\lambda_a^3) = \operatorname{sgn}(\lambda_a)$). On a redundant grouped panel spanning at most $n/3$ distinct group columns, $\Phi_P^\top \Phi_P \simeq (n/L) I_r$ breaks down, degrading out-of-sample recovery relative to a dispersed panel of the same size $n$.

Note that this sign distinction applies to matrix eigenvalues rather than individual off-diagonal entries. Entrywise signs reflect specific biological pairs on a chosen phenotype scale—in yeast log fitness, 65.7% of the 1,399 measured co-complex pairs have positive residuals whereas 72.4% of the 123 measured whole-genome-duplication paralogue pairs [16] have negative residuals—whereas eigenvalue signs obey the algebraic zero-diagonal trace law $\sum_a \lambda_a = \operatorname{tr}(H) = 0$, which requires eigenvalues of both signs for every non-zero $H$ even if all off-diagonal entries are positive. Conversely, a positive-semidefinite Gram matrix $F F^\top$ ($\Lambda^2 \geq 0$) can already exhibit negative off-diagonal entries whenever two external-gene profiles have opposite orientation ($f$ and $-f$, inner product $-\|f\|_2^2$).

#### 6.3 Paired held-out test and cross-replicate signal-normalised error reduction

Supplementary Table S2 reports the full paired out-of-sample comparison (Fig. 5d of the main text). For evaluation on the unmeasured $U \times U$ block (for example, predicting 44,850 pairs among the external genes in K562 at $n = 24$ from 276 pairs within the panel and 7,200 pairs linking the panel to the 300 external genes), unpenalised ($\eta = 0$) minimum-norm least-squares additive offsets in equation (S7) are projected out separately from $\widehat{Z}_{UU}$ and from the measurements in the second replicate on the observed test mask (assigning $r = 0$ if either residual standard deviation falls below $10^{-10}$, so purely additive predictions vanish up to floating-point precision), and Pearson's $r$ is averaged over the three panels within a draw and over 512 paired draws. Full-dataset replicate residual correlations (0.37 in K562 versus 0.24 in Jurkat) and full-dataset dimensions (11.84 [9.10 on the 378-gene intersection] versus 20.08) both differ between the two human cell lines, so two cell lines cannot separate noise level from total dimensionality in explaining the larger $\Delta r$ in K562.

**Supplementary Table S2. Panel dimension and prediction of held-out interactions.** Both designs partition the exact same $3n$ complex-annotated genes into three $n$-gene panels within each draw. G and D denote grouped ($n/3$ triples per panel) and dispersed ($n$ distinct complex groups per panel) designs, respectively; differences report dispersed minus grouped, with one conditional Monte Carlo standard error of the paired difference in parentheses. Paired draw counts are 2,048 for pooled dimension and 512 for prediction against the second replicate on $|U| = 300$ external genes (44,850 external pairs in complete human screens; observed test pairs in yeast). Rep.-2 MSE red. and Signal $R^2_{\text{sig}}$ report percentage squared-error reductions relative to predicting zero residual interaction on the second replicate and after cross-replicate signal normalisation (equation (S63)), respectively.

| | | Pooled dimension | | | Held-out correlation $r$ | | | Rep.-2 MSE red. (%) | | | Signal $R^2_{\text{sig}}$ (%) | | |
|---|---|---|---|---|---|---|---|---|---|---|---|---|---|
| Dataset | $n$ | G | D | $\Delta D$ (s.e.) | G | D | $\Delta r$ (s.e.) | G | D | $\Delta$ (s.e.) | G | D | $\Delta$ (s.e.) |
| K562 | 12 | 2.66 | 2.88 | +0.22 (0.031) | 0.0481 | 0.0601 | +0.0120 (0.0023) | 0.38 | 0.49 | +0.11 (0.03) | 1.07 | 1.40 | +0.33 (0.09) |
| K562 | 18 | 3.28 | 3.65 | +0.37 (0.029) | 0.0847 | 0.1155 | +0.0307 (0.0023) | 0.93 | 1.30 | +0.37 (0.03) | 2.64 | 3.69 | +1.05 (0.10) |
| K562 | 24 | 3.90 | 4.32 | +0.42 (0.027) | 0.1260 | 0.1690 | +0.0430 (0.0019) | 1.64 | 2.27 | +0.63 (0.04) | 4.60 | 6.38 | +1.78 (0.10) |
| Jurkat | 12 | 2.15 | 3.08 | +0.93 (0.032) | 0.0064 | 0.0052 | −0.0011 (0.0008) | −0.10 | −0.09 | +0.02 (0.01) | −0.47 | −0.38 | +0.08 (0.05) |
| Jurkat | 18 | 2.44 | 4.02 | +1.58 (0.031) | 0.0124 | 0.0159 | +0.0035 (0.0009) | −0.02 | 0.01 | +0.02 (0.01) | −0.07 | 0.04 | +0.11 (0.03) |
| Yeast | 24 | 2.06 | 3.14 | +1.08 (0.047) | 0.0166 | 0.0235 | +0.0069 (0.0011) | −1.15 | −0.19 | +0.97 (0.19) | −5.38 | −0.88 | +4.49 (0.84) |
| Yeast | 36 | 2.38 | 4.43 | +2.05 (0.046) | 0.0227 | 0.0348 | +0.0121 (0.0011) | −0.26 | 0.01 | +0.27 (0.04) | −1.27 | 0.01 | +1.28 (0.20) |
| Yeast | 48 | 2.78 | 5.88 | +3.10 (0.041) | 0.0271 | 0.0475 | +0.0204 (0.0012) | −0.03 | 0.13 | +0.16 (0.03) | −0.19 | 0.55 | +0.73 (0.13) |

**Supplementary Table S3. Paired human offset-refitting control at $n = 24$ genes over 1,024 common draws (supporting Supplementary Fig. S2 and Supplementary Note 4).** On each complete human dataset, identical 24-gene subsets compare equation (S53) ($\delta_n = 0$), fixed full-matrix replicate residuals $(X_n, Z_n)$ without refitting, and residuals refitted independently per replicate within each subset. The last column divides $|\text{Refitted} - \text{Fixed}|$ at $n = 24$ by the total refitted rise from $n = 24$ to full size $L$.

| Dataset ($L$) | Rep. $r$ | Eq. (S53) | Fixed (24) | Refitted (24) | Refit − Fixed (s.e.) | Full $D_L$ | Share |
|---|---|---|---|---|---|---|---|
| K562 (448) | 0.370 | 5.05 | 5.09 (0.079) | 4.92 (0.076) | −0.169 (0.020) | 11.84 | 2.4% |
| K562 (378) | 0.382 | 4.61 | 4.49 (0.075) | 4.42 (0.072) | −0.069 (0.024) | 9.10 | 1.5% |
| Jurkat (378) | 0.236 | 5.08 | 5.09 (0.150) | 4.93 (0.153) | −0.164 (0.030) | 20.08 | 1.1% |

To quantify squared-error reduction relative to true signal variance without single-replicate noise inflation, write $H^{(1)}$ and $H^{(2)}$ for the test-block residuals in replicates 1 and 2 and $Z$ for the residualised prediction built strictly from replicate 1 ($Z \perp \varepsilon^{(2)}$). Over pairs observed in both replicates, define

$$R^2_{\text{sig}} = \frac{\sum_{i<j} \left[2H^{(2)}_{ij} Z_{ij} - Z^2_{ij}\right]}{\sum_{i<j} H^{(1)}_{ij} H^{(2)}_{ij}}. \tag{S63}$$

Because $\mathbb{E}[(H^{(2)}_{ij})^2] = H^2_{ij} + \sigma^2_{2,ij}$ is inflated by assay noise in replicate 2, normalising instead by the cross-replicate inner product gives unbiased denominator expectation $\sum_{i<j} \mathbb{E}[H^{(1)}_{ij}]\mathbb{E}[H^{(2)}_{ij}] = \sum_{i<j} H^2_{ij}$, while the numerator has expectation $\sum_{i<j} \mathbb{E}[2(H_{ij} + \varepsilon^{(2)}_{ij})Z_{ij} - Z^2_{ij}] = \sum_{i<j} \left(H^2_{ij} - \mathbb{E}[(H_{ij} - Z_{ij})^2]\right)$, the exact two-body signal squared-error reduction. At $n = 24$ panel genes in K562, $R^2_{\text{sig}}$ rises from 4.60% (grouped) to 6.38% (dispersed) over all 44,850 external pairs, and from 10.31% to 13.95% on complex-annotated external genes (where held-out correlation rises from 0.190 to 0.248). In Jurkat and yeast, by contrast, squared-error reductions on the primary external pool remain near zero or negative (Supplementary Table S2). In all resampled comparisons, the withheld unit is a pair within $U$ inside a draw, and Monte Carlo standard errors quantify conditional sampling precision on the published datasets rather than variance between independent biological experiments.

**Supplementary Table S4. Summary of physical and mathematical symbols used in the main text and Supplementary Notes 1–6.** All interaction and observation-mask matrices are real, symmetric and zero on the diagonal.

| Symbol | Definition | Physical and statistical meaning |
| --- | --- | --- |
| $L,\ n$ | $4 \le n \le L$ | Total pool size ($L$) and sampled subset or panel size ($n$) |
| $Y_{ij},\ M_{ij}$ | $M_{ij} \in \{0, 1\}$, $M_{ii} = 0$ | Symmetrised pairwise readout $Y_{ij}$ and binary observation mask ($d_i = \sum_j M_{ij}$) |
| $b,\ u_i,\ H_{ij}$ | $Y_{ij} = b + u_i + u_j + H_{ij}$ | Common baseline $b$, individual offset $u_i$ ($\eta = 10^{-4}$ penalty) and pairwise coupling ($H_{ii} = 0$) |
| $A,\ T,\ D_L$ | $A = \mathrm{tr}(H^2),\ T = \mathrm{tr}(H^4)$ | Two-step and four-step closed-walk sums and full-matrix participation ratio $D_L = A^2/T$ |
| $r_i,\ B,\ Q$ | $r_i = \sum_j H_{ij}^2$ | Row coupling strength $r_i$, row concentration $B = \sum_i r_i^2$ and pair fourth sum $Q = \sum_{i,j} H_{ij}^4$ |
| $p_m,\ a_n,\ b_n$ | $p_m = (n)_m/(L)_m$ | $m$-index inclusion probability and finite-sample rational weights in equations (3) and (4) |
| $X_{ij},\ Z_{ij},\ P_{ij}$ | $P_{ij} = X_{ij} Z_{ij}$ | Zero-filled replicate residual matrices on common mask $M$ and entrywise cross-product |
| $S,\ R,\ C,\ V$ | Cross-replicate sums | $S = \sum_{ij} P_{ij}$, $R = \sum_i (\sum_j P_{ij})^2$, $C = \sum_{ij} P_{ij}^2$ and $V = \mathrm{tr}[(XZ^\top)^2]$ |
| $\pi_4, \pi_2, \pi_1, \pi_{11}$ | Mask motif fractions | Observed fractions of 4-cycles, 3-index wedges, single pairs and distinct unordered pair products |
| $q_0,\ q,\ \widehat{E},\ \widehat{T}$ | Equations (S37), (S38) and (S45) | Repeated-pair fourth-moment contrast $q_0$, truncated $q = [q_0]_+/\pi_1$, and corrected moments |
| $\mathrm{IPR}(v)$ | $L \sum_{i=1}^{L} v_i^4$ ($\lVert v \rVert_2 = 1$) | Normalised inverse participation ratio (1 uniform, $3L/(L + 2)$ random, $L/s$ on $s$ sites) |
| $P,\ U,\ F,\ \widehat{Z}_{UU}$ | Equation (S59) | $n$-gene panel $P$, external gene set $U$ ($\lvert U \rvert = 300$), shrunk profiles $F$ and pair predictor |
